# Plasmid clustering slows redistribution driving a trade-off between growth and plasmid stability

**DOI:** 10.64898/2026.12.07.771820

**Authors:** Mark Jayson Cortez, Charilaos Giannitsis, Amanda M. Alexander, Matthew R. Bennett, Oleg Igoshin, Krešimir Josić

## Abstract

High-copy-number plasmids are usually assumed to freely diffuse in the cytoplasm, segregating randomly at cell division. These assumptions imply vanishingly small plasmid loss probabilities that are inconsistent with experimental measurements. Microscopy further challenges this view, revealing that ColE1-type plasmids form largely immobile clusters at the cell poles. To understand how this spatial organization impacts plasmid inheritance and loss, we develop a stochastic model that restricts inter-pole exchange to the unclustered plasmid pool and couples ColE1 plasmid replication, clustering dynamics, and cell division. In this model, sequestration of the majority of plasmids slows down post-division equilibration of their spatial distribution. This effect yields a counterintuitive prediction about growth across different media: despite carrying more plasmids on average, faster-growing cells can exhibit higher plasmid loss rates because rapid cell division truncates equilibration. We confirm this prediction experimentally using a fluctuation-based assay that isolates loss events from subsequent growth. The results show that, as the generation time increases from 30 to 52 minutes, the loss probability decreases by more than 20-fold while plasmid copy numbers fall by 43%. Together, these results demonstrate that growth rate, rather than copy number alone, is a key determinant of ColE1 plasmid stability. Thus, there is a fundamental trade-off between rapid host growth and reliable plasmid maintenance, with implications for host cell-plasmid co-evolution and design principles for synthetic biology.

**Author summary:** Plasmids are small, circular pieces of DNA that enable bacteria to acquire new traits and are widely used in biotechnology. With many identical plasmid copies in each cell, it is commonly assumed that each daughter cell will inherit some of them because random partition leads to a vanishing chance of leaving a daughter cell plasmid-free. However, relatively high loss rates have been observed experimentally. This contradiction can be potentially explained by the observation that plasmids often form localized clusters near cell poles. We therefore asked what effect such clustering has on the probability of plasmid loss at cell division. To answer this question, we built a computational model combining plasmid replication, clustering, and plasmid movement. The model shows that clustering reduces the pool of unclustered plasmids that move through the cell, leading to slower balancing of plasmid numbers between cell poles. This effect is more pronounced in cells that divide quickly, increasing the chance a daughter cell will inherit no plasmids. We confirmed this prediction experimentally, showing that cells that divide faster are more likely to lose plasmids despite carrying more of them. Thus, the time for plasmids to redistribute between cell poles impacts how often plasmids are lost, revealing a trade-off between rapid host growth and plasmid maintenance.

## Introduction

Plasmids are autonomously replicating, mobile pieces of extrachromosomal DNA with vital roles in shaping bacterial physiology, virulence [1–4], as well as the ecological interactions within and evolution of microbial communities [5–7]. Plasmids are also foundational tools of biotechnology as they can be introduced into microbes to control recombinant gene expression and therefore define the behavior of engineered cells and populations [8–10]. Yet, despite their importance for both natural and engineered cells, plasmids are constantly at risk of being lost from their host lineages.

To mitigate the probability of loss during cell division, plasmids have evolved several strategies [11–14]. A ubiquitous mechanism that increases plasmid stability is copy number control through negative feedback regulation of replication [12, 15]. Low-copy number plasmids additionally rely on active partitioning systems that employ molecular motors to segregate plasmids to opposite poles during division [11, 16]. High-copy number plasmids, on the other hand, typically do not encode active partitioning systems [17]. They are traditionally thought to diffuse freely in the cytoplasm and randomly segregate during cell division [17, 18]. Under random segregation, the probability that a daughter cell inherits no plasmids depends solely on copy number, *N*, and equals *p* = 2^(1*−N*)^. For a plasmid with a mean copy number of 40, the theoretically predicted probability is thus vanishingly small, equaling approximately 2 *×* 10^*−*12^. However, such extremely small loss probability is inconsistent with experimental observations. For example, for a commonly used ColE1 derivative (pBR322), the indirectly inferred probability of generating a plasmid-free cell per division is several orders of magnitude higher than predicted under random segregation [19, 20]. Furthermore, ColE1 plasmid stability does not correlate reliably with copy number, contradicting a purely random distribution model [20, 21].

A potential resolution to this contradiction comes from microscopy studies revealing that ColE1 plasmids are not uniformly distributed in the cytoplasm but clustered [22–24] and clusters are localized preferentially at the poles [23, 24]. Super-resolution microscopy and single-molecule fluorescence in situ hybridization (smFISH) on fixed cells [24] show a mixed distribution of large clusters excluded by the nucleoid, and randomly distributed single ColE1 plasmids. Plasmid clusters are thought to form through two main mechanisms: multimerization, where errant segregation of the newly synthesized plasmid during plasmid replication or recombination events between two plasmids can create tandem sequence repeats on the same plasmid molecule [18, 25], and aggregation, where multiple separate plasmid molecules associate through currently unknown interactions [26]. Live-cell imaging has revealed dynamic binding and unbinding between free and clustered plasmids [26], an observation consistent primarily with an aggregation based mechanism for cluster formation. In addition, live-cell tracking of plasmid diffusion shows that, unlike the large clusters at the poles, single plasmids are able to traverse the nucleoid and reach the opposite cell pole [26]. Thus, aggregation shapes the spatial distribution of ColE1 plasmids, sequestering some of them at cell poles, and allowing only a fraction to diffuse freely. Theoretical approaches show that clustering and other mechanisms affecting segregation can amplify inheritance fluctuations [27]. However, how dynamic clustering, replication control and cell cycle length impact plasmid-loss probability remains unclear.

To address this question, here we describe a stochastic model that integrates ColE1 plasmid replication, clustering, and diffusion within the spatial context of a dividing bacterial cell. We modeled clusters as immobile structures localized at cell poles, restricting inter-pole plasmid exchange to the free (unclustered) plasmid pool, and used previously published results to infer model parameters governing plasmid replication [28] and clustering [23, 24, 26]. All plasmids are initially assumed to be located at the old pole of a newborn cell. As the cell grows the new pole is populated via diffusion of free, unclustered plasmids. The model predicts that the asymmetry in plasmid numbers between poles relaxes slowly over the cell cycle when clustering restricts the number of mobile plasmids. This yields a counterintuitive prediction: faster-growing cells exhibit higher plasmid loss rates per division despite higher mean copy numbers because rapid division truncates the equilibration process. We validated this prediction experimentally by measuring loss rates in media supporting progressively slower growth rates and lower mean plasmid copy numbers. We found that loss probability decreases more than 20-fold as generation time increases from 30 to 52 minutes. Our results demonstrate a previously unknown trade-off between plasmid stability and host cell fitness and provide a mechanistic framework explaining how this trade-off emerges from clustering-imposed constraints on the timescale of intracellular plasmid redistribution.

## Results

### A stochastic model that describes plasmid replication, clustering and diffusion

To understand the impact of clustering on plasmid stability, we developed a stochastic model that accounts for the fundamental biological processes that determine plasmid copy number and their spatial organization: replication, diffusion, cluster formation, and cluster dissociation (Fig 1A). We calibrated the model using experimental measurements and then leveraged it to make biologically relevant predictions about plasmid inheritance and loss.

**Fig 1.**
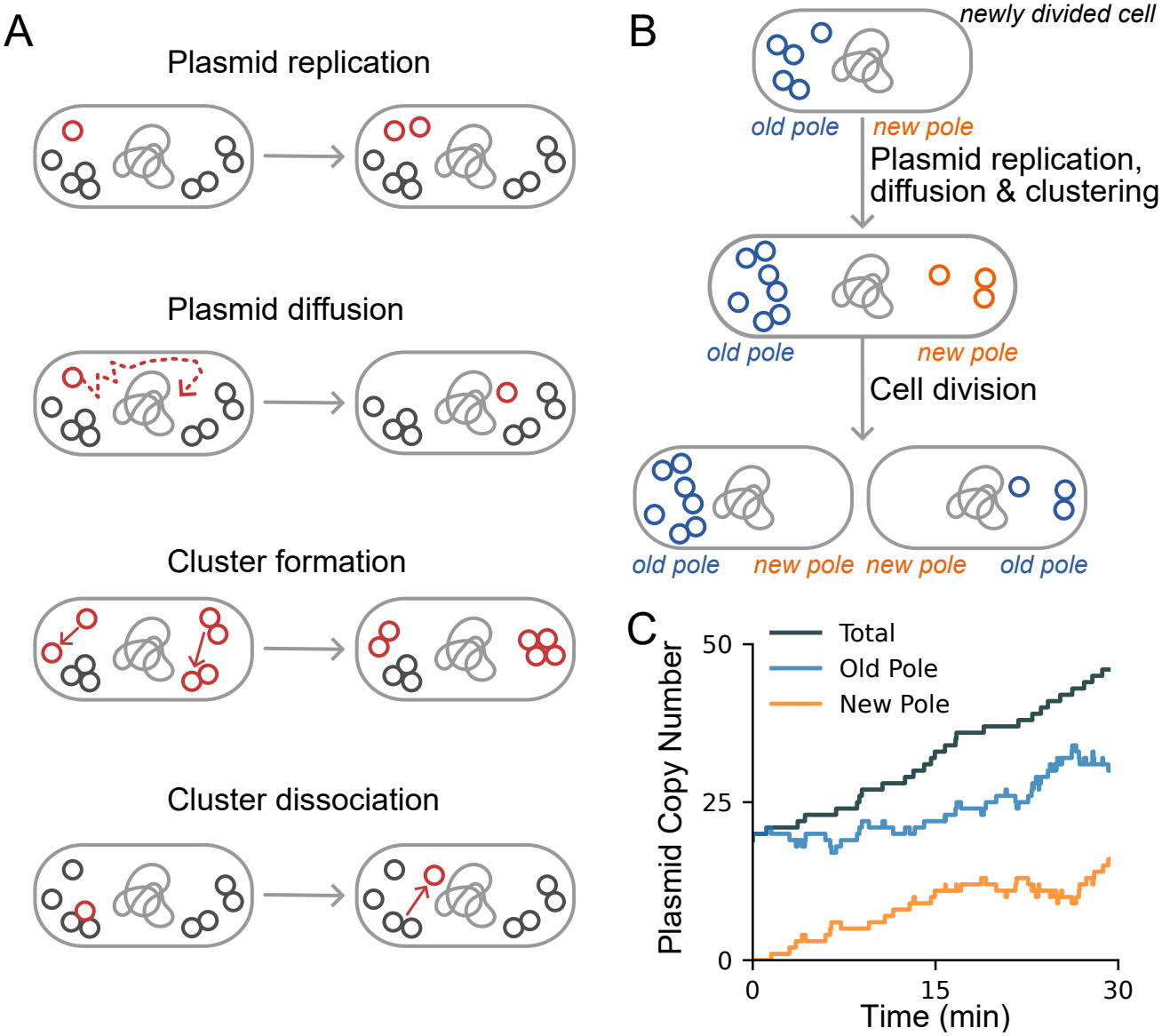
Model description. (A) The four fundamental biochemical processes included in our stochastic model (each highlighted by the plasmids in red): plasmid replication, plasmid diffusion, cluster formation (either via free plasmids adding on to a cluster or via two clusters combining), and cluster dissociation. Solid arrows indicate binding and unbinding reactions and dashed arrows indicate plasmid diffusion. (B) Simulating vertical plasmid transmission across lineages. (C) Representative trajectories of the total and pole specific copy numbers for a single cell with a 30 min generation time.

We started with a stochastic model of the spatial organization of plasmids within a cell. Because plasmid clusters are excluded from the nucleoid-occupied region [22, 24], we model the cell using two compartments, each representing a pole. Within each compartment, plasmids can be either free or belong to an immobile cluster. Free plasmids associate with other free plasmids or with existing clusters at a constant rate, *β*, forming new clusters or enlarging existing ones. Existing clusters also grow via cluster-cluster associations with rate constant *γ*. Clusters shrink when a single plasmid dissociates from a cluster with rate *κ*. For simplicity, we assume that the rates *β, γ* and *κ* remain constant as the cell grows.

Instead of modeling diffusion explicitly, we track the number of free and clustered plasmids at each pole. We assume only free plasmids travel between the poles, switching between the two compartments with rate *ρ* [26]. While immobilization of large clusters has been observed [26], the exact size threshold at which clusters remain fixed at a pole is not known. We hence assume that only individual plasmids and no clusters can cross the nucleoid-occupied region.

Finally, we assume both free and clustered plasmids can replicate. The replication rate depends on the total plasmid copy number in the cell, and each replication event produces a new free plasmid at the same pole as the replicated plasmid. We adopt an inhibitor-dilution model of copy number control appropriate for ColE1 plasmids [12, 28] (See Methods). The model includes five parameters: the exponent, *n*, which sets the sensitivity of the copy-number feedback, the RNA I inhibition threshold, *s*_0_ [28, 29], and three parameters, *α*_I_, *α*_II_, and *d*, governing RNA I and RNA II transcription and degradation, respectively.

To capture plasmid transmission from mother to daughter cells we assume that at division each daughter inherits all plasmids from one of the two maternal poles (Fig 1B). All inherited plasmids are placed at the old pole of the daughter cell, with the new pole initially empty (Fig 1C). The new pole is populated during the cell cycle by free plasmids that cross from the old pole, replicate and seed the formation and growth of new clusters. Thus, the states of the two poles at the end of the mother’s cell cycle define the initial states of the two daughter cells. To avoid an exponential increase in the number of simulated cells, we follow a cell lineage by randomly selecting one daughter at each division.

We provide a detailed description of the model and an explanation of how model parameters were inferred in the Methods.

### The model reproduces observed single-cell plasmid dynamics

We first asked whether the model reproduces experimentally observed spatial and temporal behaviors of ColE1-derived plasmids at the single-cell level. In particular, it has been observed experimentally that i) based on inheritance patterns, plasmid count is higher at the old pole at the time of division [26]; ii) free plasmids are equidistributed between the poles [24], and hence the asymmetry in plasmid numbers between poles is due primarily to an excess of clusters at the old pole; and iii) the probability of plasmid replication initiation remains constant over the cell cycle [30].

In our stochastic model, plasmid numbers consistently remain lower at the new pole over the lifetime of the cell (Fig 1C and Fig 3D). In simulations, the most pronounced asymmetry occurs in large clusters (size *>* 4 in Fig 2A), with the old pole containing, on average, 1.56 such clusters compared with 0.55 at the new pole (Cohen’s *d* = 1.41). In contrast, among the smaller cluster sizes, only the free plasmids show a moderate difference between poles (mean counts: 10.5 at the old *vs*. 8.86 at the new pole, Cohen’s *d* = 0.56), and the differences for clusters of size 2–4 were comparatively small (Cohen’s *d* = 0.12 *−* 0.20).

**Fig 2.**
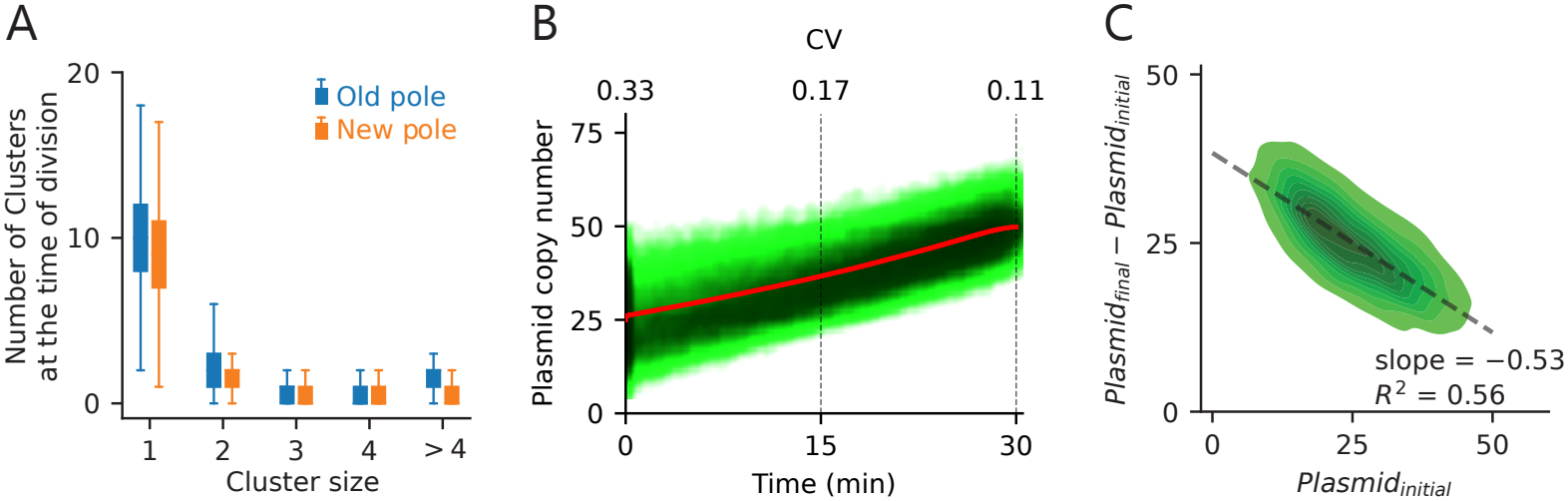
Model predictions match experimental single-cell plasmid dynamics. (A) Box plots showing the distribution of free plasmids and clusters at the old (blue) and new pole (orange) of a cell right before cell division. (B) Trajectories of plasmid copy number over time (green; color intensity indicates trajectory overlap) and their mean (red). (C) The difference between final and initial copy number decreases as a function of initial copy number. A daughter cell inheriting fewer plasmids experiences about one additional replication event per two fewer inherited plasmids.

**Fig 3.**
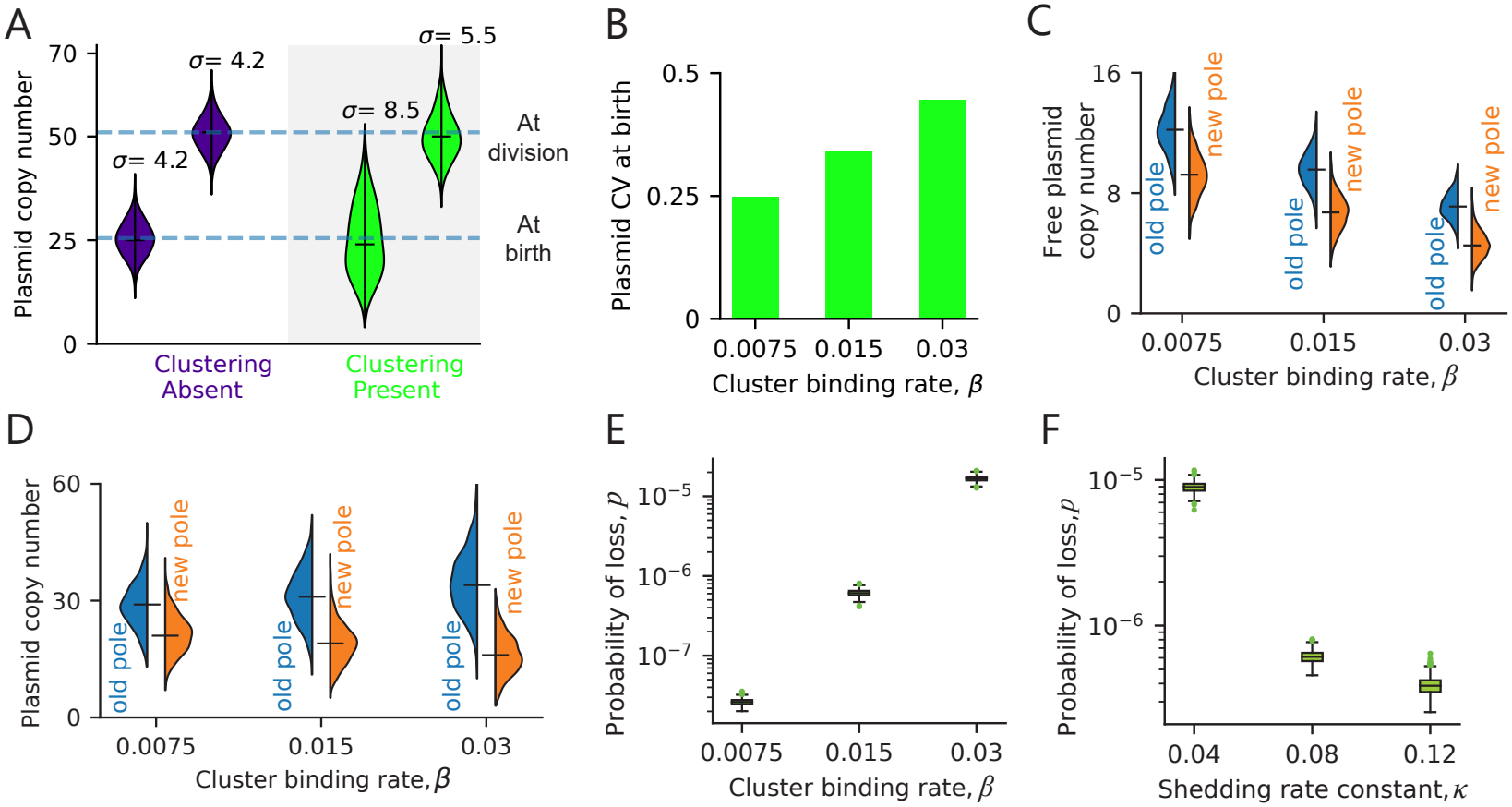
Clustering impacts plasmid copy number variance, plasmid asymmetry, and stability. (A) Violin plots showing plasmid copy number distributions at cell birth and immediately before division, for a model with (green) and without (purple) clustering. (B) Coefficient of variation (CV) of inherited copy number at different cluster binding rates, *β*. The CV was computed from the inherited copy numbers of 1,000 simulated cells sampled along a single lineage. (C) Distribution of free plasmids at the old pole (blue) and new pole (orange) at different binding rates. (D) Plasmid copy number distribution in the old pole (blue) and the new pole (orange) at different binding rates. (E) Loss rate distribution for varying binding rates, and (F) plasmid shedding rates, *κ*. Lineage simulations of the full model, including replication and clustering-mediated segregation, were used to track plasmid loss across generations.

Beyond reproducing this experimentally observed asymmetry, the model predicts its structural origin. All plasmids are initially located at the old pole of a newborn cell. Free plasmids and small clusters equilibrate between the poles by the time of division (Fig 2A). However, large clusters (*>* 4 plasmids) are rarely observed in the new pole at the time of cell division (Fig 2A); instead, these immobile aggregates remain concentrated at the old pole, where their disassembly requires successive dissociation steps. This agrees with experimental observations and suggests that the asymmetry in total plasmid counts is caused by larger, slowly-dissolving plasmid aggregates.

We next asked how copy number-dependent plasmid replication unfolds within a cell over a 30-minute generation time. Representative single-cell trajectories show that copy number doubles between cell birth and division, as required for it to remain stable on average. The number grows approximately linearly over the length of the cell cycle (Fig 2B) in agreement with experimental findings that initiation of plasmid replication occurs at a constant rate throughout the cell cycle [30].

In addition, copy number variability across the population decreases over the course of the cell cycle (Fig 2B). This behavior is consistent with theoretical analyses of inhibitor-dilution control, which predict that negative feedback dynamically suppresses stochastic copy-number fluctuations [12, 31]. Cells inheriting fewer plasmids undergo more replication events over the cell cycle compared to cells inheriting a larger number (Fig 2C). On average, inheriting two additional plasmids results in one fewer replication event, indicating that negative feedback compensates for about half of the variability in plasmid copy number introduced at cell division.

Therefore, our model shows that clustering and inter-pole diffusion have competing effects on plasmid distribution and inheritance. Clustering sequesters plasmids at one pole, promoting asymmetry, while diffusion redistributes free plasmids between poles increasing symmetry. Of these processes, clustering is the least constrained by experimental data (See Supporting Information). We therefore next varied clustering parameters within biologically realistic ranges to determine their impact on within-cell plasmid distribution.

### Plasmid clustering increases copy number variance, inheritance asymmetry, and loss probability

To determine the impact of plasmid clustering on their spatial distribution and stability, we compared plasmid distributions at the end of the cell cycle in models with and without clustering (Fig 3A). In the absence of clustering, the asymmetry in plasmid counts between the poles becomes negligible (Fig. S3). This loss of asymmetry can be explained by further comparison to a model where plasmids are segregated binomially at partition, *i*.*e*. each plasmid is assigned with equal probability to one of the daughter cells after division. Comparing the distributions using the Wasserstein-1 distance, which measures the minimum average movement in plasmid copy number required to transform one distribution into another, shows that the plasmid distributions are similar in the binomial partitioning and no clustering model (Wasserstein-1 distances of 0.431 plasmid copies at the old, and 0.590 plasmid copies at the new pole). This suggests that the diffusion of plasmids between the poles is sufficiently fast to balance their counts in the absence of clustering.

Thus, clustering increases asymmetry, and hence the variance in the number of inherited plasmids (Fig. 3A). This is a consequence of clustered plasmids segregating in groups and effectively amplifying low-number partitioning noise [27]. In a binomial partitioning model, plasmid copy-number noise (quantified by the coefficient of variation, CV) decreases over the course of the cell cycle (Fig. S5). Hence, although mechanisms of copy number control reduce the variability in total plasmid number over the cell cycle, clustering increases the variance in inherited plasmid number at cell birth.

To determine the sensitivity of the variability in inherited plasmids to clustering, we next varied the cluster binding rate, *β*. The CV of inherited plasmid number increased with their tendency to cluster (Fig 3B). We hypothesized that since only free plasmids diffuse between cell poles, clustering reduces plasmid transfer to the new pole and thus negatively impacts plasmid stability. Consistent with this hypothesis, increasing clustering rate, *β*, reduced the average number of free plasmids at both cell poles (Fig. 3C), as a greater tendency to cluster resulted in more plasmids being trapped in immobile aggregates. Consequently, fewer plasmids were available to diffuse, resulting in a lower average copy number at the new pole when the cell divided (Fig. 3D). Because the model assumes that all plasmids initially reside at the old pole, including those in clusters, increased clustering results in more plasmids remaining at the old pole at the time of division.

The increased asymmetry in plasmid distribution observed in Fig 3D also correlates positively with the probability of plasmid loss. Increasing the cluster binding rate led to an increase in the probability of plasmid loss (Fig 3E). This can be counteracted by increasing the plasmid dissociation rate, *κ* (Fig 3F). Thus, clustering impairs plasmid stability by trapping copies in immobile clusters and increasing asymmetry between the poles.

### Faster growth increases plasmid loss through clustering-mediated asymmetry

Our model predicts that clustering reduces diffusion of plasmids between poles, and increases the probability of plasmid loss (Fig 3A and E). We therefore hypothesized that when plasmid numbers at the end of the cell cycle are held fixed, a shorter cell cycle allows plasmids less time to diffuse between poles, increasing imbalance in plasmid copy numbers between the poles, and increasing the probability of plasmid loss. However, cells cultured in rich media to achieve faster growth also maintain higher ColE1 plasmid copy numbers [32]. Higher plasmid copy numbers typically decrease the probability of loss, potentially counteracting the increased imbalance between poles in faster growing cells. Thus plasmids in faster growing cells have less time to equilibrate between the two poles, but these cells contain more plasmids on average. To understand how this “tug-of-war” affects the probability of plasmid loss, we adopted growth-rate dependent replication parameters [28] (Fig. 4A).

**Fig 4.**
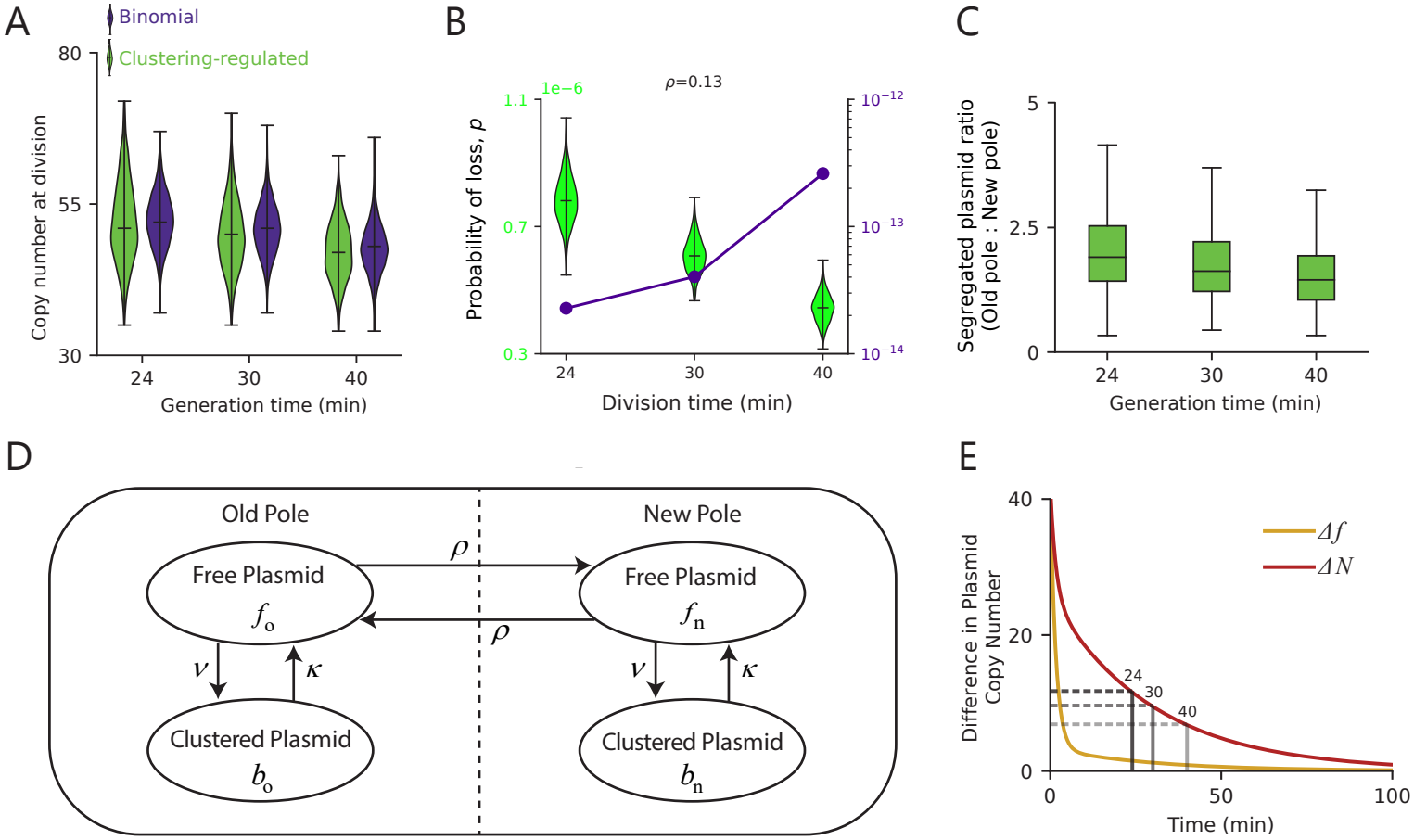
Clustering-driven segregation links faster growth to increased plasmid loss. (A) Copy number distributions before division for the clustering (green) and binomial segregation model (purple) for three different division times. Our model reproduces the trends observed in [28]. Parameter values used in the simulations are given in Supporting Table S3. (B) Plasmid loss probability as a function of generation time for binomial segregation (purple, theoretical prediction calculated by averaging 2^1*−N*^ over the pre-division copy numbers generated by simulations of the binomial segregation model) and the clustering model (green, simulation results) show opposing trends. (C) Ratio of plasmids segregated to the old pole to those segregated to the new pole for the three division times. (D) Schematic describing the variables in a reduced ODE model of free and clustered plasmids at the two poles. (E) The evolution of asymmetry variables in the ODE model shows that free-plasmid asymmetry (yellow) equilibrates rapidly compared to total plasmid asymmetry (red). The asymmetry for the three generation times in panel A are indicated by grey lines. Initial conditions were Δ*f* (0) = Δ*N* (0) = 42. Here *N* = 42, *β* = 0.015, *κ* = 0.08, and *ρ* = 0.13.

Our model shows that, for physiologically realistic parameters, the effect of clustering-induced imbalance between poles dominates, as increased cell cycle length decreases plasmid loss probability (Fig. 4B and Fig. S6). In the absence of clustering, plasmids are free and balance between copy numbers at the poles is established quickly (~4 min), as described in the Methods. However, the decrease in the total number of plasmids in slowly growing cells amplifies stochastic fluctuations in inheritance, increasing the probability of loss. To quantify the effects of generation time and copy number separately, we next varied the two independently.

When copy number was held fixed and generation time was varied, the fold change in plasmid-loss probability was 4.042 under the lower copy number condition (47 copies) and 7.360 under the higher copy number condition (52 copies). Conversely, when generation time was held fixed and copy number was varied, the fold change was 2.281 at *τ* = 24 min and 4.161 at *τ* = 40 min. Overall, varying generation time produced larger fold changes in plasmid-loss probability than varying copy number, suggesting that plasmid loss was more sensitive to changes in generation time over the ranges considered. The corresponding posterior distributions, posterior summaries, and 95% credible intervals are provided in Fig. S7 and Table S5.

We next examined how generation time and copy number affected plasmid inheritance. When division time was held fixed, the distributions of plasmid partitioning ratios (old:new) were highly similar across the different copy numbers considered (Fig. S8), with pairwise Wasserstein-1 distances ranging from 0.066 to 0.127. Given that the mean partitioning ratios ranged from approximately 1.593 to 1.717, these relatively small distances indicate that copy number had little effect on the overall distribution of plasmid partitioning ratios. When copy number was held fixed across different generation times, shorter generation times produced greater asymmetry (Fig. S9), with mean plasmid partitioning ratios decreasing from approximately 1.829 at 24 min to 1.638 at 30 min and 1.427 at 40 min. Pairwise Wasserstein-1 distances between the corresponding ratio distributions ranged from 0.227 to 0.470, with the largest distance occurring between the 24- and 40-min generation times.

The asymmetry in plasmid number between cell poles directly results in asymmetric plasmid inheritance, with daughter cells inheriting the old pole consistently receiving more plasmids than those inheriting the new pole (Fig. 4C). This effect is particularly evident in the upper tail of the distribution: the probability that the old-pole daughter inherits at least three times as many plasmids as the new-pole daughter decreases from 17.2% at a 24-minute division time to 9.4% at 30 minutes and 6.4% at 40 minutes. Thus, while asymmetric inheritance persists across all growth rates, extreme segregation events become increasingly less frequent as the division time increases.

We next sought to analytically quantify the impact of clustering on the timescale of plasmid equilibration between the poles. Because our stochastic clustering model is difficult to analyze directly, we introduced a simpler model that captures its dynamics. In this model, free plasmids cross between poles and switch between a free state and a bound, immobile state at constant rates (Fig 4D). To isolate the effect of clustering, we assumed a constant number of plasmids, *N*, with no replication, and that all plasmids start at the old pole. We then defined a reduced system of ordinary differential equations for the average number of free (*f*_o_ and *f*_n_), and bound plasmids (*b*_o_ and *b*_n_) at the old and new poles, respectively (See Methods). Numerical solutions of this system show that the asymmetry in free plasmid number between the poles, Δ*f* = *f*_o_ *− f*_n_, equilibrates rapidly compared to total plasmid number asymmetry Δ*N* = (*f*_o_ + *b*_o_) *−* (*f*_n_ + *b*_n_) (Fig. 4E), justifying a quasi-steady state reduction. This reduction is further justified by an eigenvalue calculation (See Methods), and results in a closed equation for total plasmid number asymmetry,

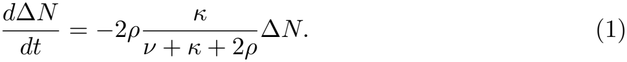

Here 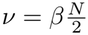 is the clustering rate (See Methods), *κ* is the dissociation rate, and *ρ* is the crossing rate. Thus, asymmetry, Δ*N*, decays exponentially at a rate set by both the crossing rate and the factor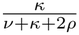. We show in the Materials and Methods that this factor is equal to Δ*f/*Δ*N*, the proportion of pole asymmetry caused by free plasmids. This rate then quantifies the impact of plasmid sequestration in an immobile state on the effective rate at which they diffuse between poles. We can compare the rate to a version of the model with only free plasmids and clustering rate *ν* = 0. In this case, the asymmetry Δ*N* decays at rate 2*ρ* rather than 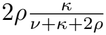. Therefore, this model predicts that clustering reduces the asymmetry decay rate by a factor of 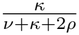. For the parameters used in previous stochastic simulation, clustering reduces the decay rate eight-fold compared to the absence of clustering (See Methods).

We can further interpret the factor 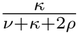 by varying its parameters. The factor is an increasing function of *κ* and a decreasing function of *ν* = *βN/*2. Thus increasing the clustering rate *β* decreases the proportion of asymmetry held by free plasmids and slows the asymmetry decay rate. This leads to higher plasmid asymmetry at the time of cell division, and increased plasmid loss probability. Alternatively, increasing cluster shedding rate *κ* increases the proportion of asymmetry held by free plasmids leading to more symmetry between poles at the time of cell division and decreased probability of plasmid loss. This result is qualitatively consistent with Figures 3E and 3F.

This simplified model agrees well with stochastic simulations across all three growth conditions (Fig. S10). Eq. 1 predicts that increasing division time leads to reduced asymmetry, since plasmids have more time to diffuse between the poles before cell division (Fig 4E). We also confirmed that similar results hold for an extended ODE model that includes replication (Fig. S11). Taken together, these modeling results confirm that elevated loss probability for faster growing cells is driven by clustering-mediated asymmetry rather than by differences in plasmid copy number.

### Experimental measurements show increased plasmid stability at lower growth rates

We next asked whether our model’s predictions about the effect of growth rate on the probability of loss agree with experimental measurements of plasmid loss rates. Typically, plasmid loss rate is inferred from assays that track the accumulation of plasmid-free cells over time from an initial population [33, 34]. However, these approaches are confounded by the difference in growth rate between plasmid-containing and plasmid-free cells, even when attempting to apply corrections [33, 35]. Therefore, to test the prediction that slower growth stabilizes ColE1 plasmids, we used a fluctuation-based assay to measure plasmid loss rates [33]. Briefly, a large number of independent cultures are each inoculated from a small plasmid-bearing population and grown for a number of divisions *G* that can be estimated from colony counts. Thereafter, each culture is assessed for the presence of plasmid-free cells (Fig. 5A). Assuming a constant probability of loss per division, *p*_loss_, the fraction of cultures without any plasmid-free cells is *p*_0_ = (1 *− p*_loss_)^*G*^. Therefore, we can estimate *p*_loss_ from *p*_0_ and *G* using only data from the cultures where no loss has occurred and thus all cells were growing at the same rate. To estimate *p*_0_ we need to distinguish plasmid-bearing from plasmid-free cells. To this end, we constructed a dual-selection system in which ampicillin selects for plasmid-bearing cells and chloramphenicol selects for plasmid-free cells (Fig. 5A, Fig. S12).

**Fig 5.**
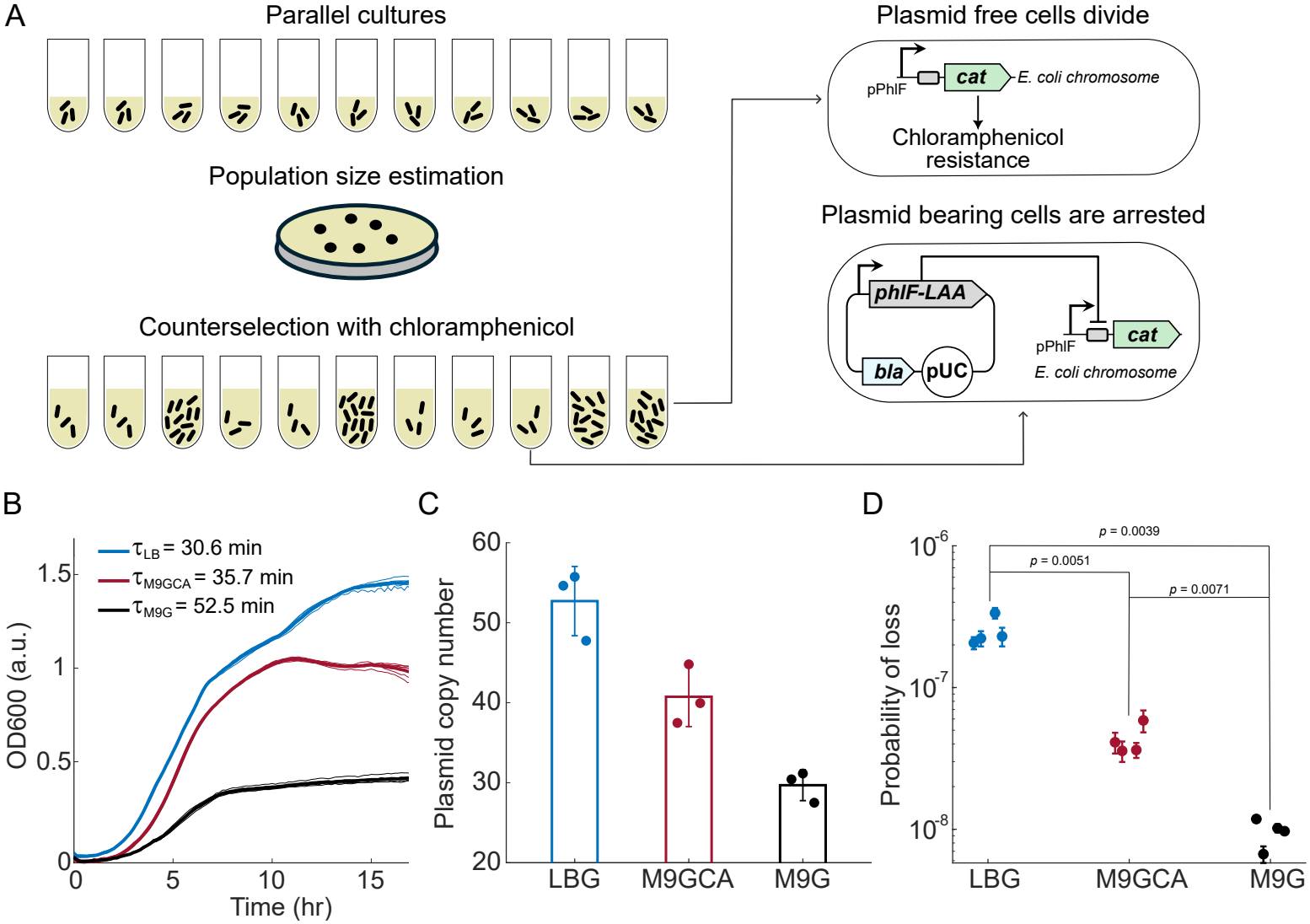
Experimental measurements of plasmid loss rates confirm the predicted trade off between plasmid stability and growth rate. (A) Overview of the fluctuation based assay. Parallel cultures are grown for several hours after which the population size is estimated and chloramphenicol is added to select for cells that lost the plasmid. Selection of plasmid-free cells is achieved by placing the PhlF repressor on the plasmid so that only plasmid-free cells can express the chloramphenicol acetyltransferase gene and grow in the presence of chloramphenicol. The PhlF repressor is tagged for degradation to ensure quick removal of expressed protein upon plasmid loss. (B) Growth curves for 5 biological replicates in LBG, M9GCA and M9G and their mean generation times. (C) qPCR measurements of plasmid copy number of cells grown till stationary phase in the three different media. Each point represents a biological replicate averaged over two technical replicates and error bars represent standard deviation. (D) Estimated probability of loss from the fluctuation assay performed in the three different media. Each point represents a biological replicate, and the error bars show standard deviation propagated from the population size estimation. *p*-values were calculated using a two-tailed Welch’s t-test.

We applied this assay to a ColE1-derived (pUC) plasmid in three media supporting progressively slower growth rates (Fig. 5B). As expected, qPCR measurements confirmed that mean plasmid copy number decreases with generation time (Fig. 5C). Despite this reduction in copy number, slower-growing cells exhibited markedly lower plasmid loss rates, consistent with the predictions of the clustering-mediated segregation model. The slowest-growing cells showed a more than 20-fold decrease in loss rate compared to the fastest-growing ones, and even a modest 5 minute increase in generation time between the two fastest conditions was sufficient to reduce the probability of loss by over 3-fold (Fig. 5D). While the experimental measurements are qualitatively consistent with the predicted trend, the observed effect is larger than what the model predicted for an even longer generation time (Fig. S6).

To determine whether this growth-rate dependence extends to other ColE1 family origins, we repeated the measurements using a pMB1-based plasmid, which retains a lower copy number and encodes the Rop protein, providing an additional layer of copy number feedback control [36–38]. Despite differences in the feedback control architecture and mean copy number, we again observed a significant reduction in loss rate in media supporting a lower growth rate (Fig. S13). Moreover, the measured loss rates were comparable between the pUC and pMB1 plasmids despite their different copy numbers. These results reinforce previous findings that plasmid copy number and stability are not well correlated for ColE1 plasmids [21].

## Discussion

To understand the dynamics of high-copy plasmid inheritance we developed a stochastic model that integrates ColE1 replication dynamics, spatial clustering and plasmid diffusion in a dividing cell. We assumed that plasmid clusters are immobile structures excluded by the nucleoid and sequestered at cell poles. The model predicts that this spatial constraint creates a persistent asymmetry in the plasmid distribution between the two poles that relaxes slowly through plasmid shedding and subsequent diffusion of unclustered plasmids. Consequently, the generation time is a critical determinant of plasmid stability as it sets the time available for intracellular equilibration. As a result, our computational framework predicts a counterintuitive trade-off between host cell fitness and plasmid stability. Fast growth rates increase plasmid loss, despite higher mean plasmid copy numbers, because rapid cell division truncates the slow pole-pole equilibration process. We validated this predicted trend in living cells, demonstrating that increasing the generation time results in a decrease in plasmid loss probability in qualitative agreement with our model. Thus, our results suggest that ColE1 plasmid instability is a result of the “race” between the slow relaxation of pole-to-pole asymmetry and the cell cycle.

Competition between within cell molecular redistribution and division time has previously been shown for yeast episomes where nuclear geometry and short mitosis prevent equilibration [39]. A related analytical framework has been developed linking finite-time partitioning and eipsome loss probabilities to transport and cell geometry [40]. In contrast, we asked how reversible plasmid clustering impacts diffusion mediated redistribution and growth-dependent plasmid loss.

The fitness-stability trade-off we identified here raises questions regarding host cell-plasmid co-evolution. On one hand, plasmids often encode conditionally beneficial genes for the host cell, which enables the evolution of mechanisms that improve plasmid maintenance. A question that arises is whether plasmids that are known to cluster have evolved compensatory mechanisms to mitigate the effect of plasmid aggregation, similar to what has been discovered for multimer resolution systems [41]. On the other hand, this trade-off raises questions about eco-evolutionary dynamics in fluctuating environments. In natural habitats nutrient availability and therefore growth rate vary over time [42]. Our model suggests that this would lead to a fluctuating plasmid loss rate, creating a dynamic plasmid retention landscape. During nutrient rich “boom” phases, rapid growth could increase plasmid loss, selecting for plasmids that provide large fitness benefits. Conversely, in nutrient poor “bust” phases slower growth would stabilize plasmid inheritance, allowing the population to act as a plasmid reservoir and prepare for the subsequent boom phase.

Our results also suggest other directions for future work. Experimental studies should dissect the biophysical and molecular basis of plasmid aggregation. It is important to determine whether clustering arises primarily from generic physicochemical effects or whether it depends on specific interactions with host factors or plasmid-encoded components [22–24, 43]. If clustering proves to be nonspecific, this would suggest that clustering-mediated plasmid instability is not a special feature of ColE1 plasmids, but rather a general consequence of the crowded, nucleoid-structured, bacterial cytoplasm.

Our approach has several limitations, and our model relies on simplifying assumptions that currently lack complete experimental justification. We assumed that only single plasmids are free to diffuse across the nucleoid. In a more realistic model clustered plasmids would remain mobile, but with an effective diffusion coefficient that decreases with cluster size. This is consistent with measurements indicating that diffusion in the bacterial cytoplasm decreases with particle size and can become strongly hindered for larger intracellular structures [44, 45]. Although such a model would be more complex, it should lead to similar dynamics with nucleoid exclusion and slow inter-pole exchange generating long-lived plasmid asymmetries. Indeed, our ODE model shows that having two populations of plasmids, one considerably more mobile than the other, will lead to the observed growth and stability trade-off.

The lack of a known mechanism for aggregation prevents us from constructing a mechanistic model of plasmid-plasmid aggregation and cluster segregation. In our model, plasmid binding and shedding rates are constant and do not depend on cluster volume or surface areas. The model also does not capture processes such as phase separation, entropic attraction or the involvement of host proteins and factors. We also assume a constant plasmid shedding rate. If plasmid clustering is mediated by weak, nonspecific interactions, clusters are likely to become more unstable as they increase in size, affecting the shedding rate. Moreover, we ignored the possibility that larger clusters may break up into smaller ones. A more accurate description of these mechanisms would increase the accuracy of our model, but we expect that it would result in qualitatively similar plasmid distribution and inheritance patterns.

On the experimental side, while our fluctuation based assay is a significant improvement over previously used plasmid loss assays, it is not without limitations. The assay assumes a constant probability of loss throughout the duration of the experiment. Recent results on the energy required to maintain the fluidity of the bacterial cytoplasm [45, 46], and therefore a constant plasmid diffusion rate, suggest that the loss rate may change as cells approach stationary phase. While we have made sure not to grow the cells past late log phase as much as possible for this reason, such effects are hard to measure and rule out even at this stage using currently available methods.

Recent advances in the throughput of microfluidic devices [47, 48], specifically the mother machine, may soon allow us to reach the throughput necessary to individually interrogate millions of cell lineages across different growth conditions and determine whether plasmid loss rate is indeed constant along a cell’s growth curve. In addition, growth in different media or any other experimental intervention that decreases growth rate is bound to have widespread and multifaceted effects on cell physiology and therefore the biochemical processes that control plasmid replication and distribution. While we observe the predicted increase in plasmid stability at longer generation times, there could be additional mechanisms that are contributing to this phenomenon that could explain the larger increase in plasmid stability in experiments compared to the model and invite future investigation. For example, growth rate changes the transcription rate of plasmid-encoded genes [49], which could be a contributing factor to plasmid instability [20].

In sum, we have extended classical models of ColE1 replication control by incorporating known features of plasmid diffusion, clustering, and segregation in dividing cells. Our results show that these mechanisms strongly impact inheritance and stability, suggesting that intracellular organization strongly shapes high-copy plasmid dynamics across generations. The model is deliberately coarse because our knowledge of the mechanisms governing plasmid dynamics remains limited. However, it makes concrete experimental predictions that we validated, and thus provides a foundation upon which to build as new details emerge, ultimately enabling fully spatial models of intracellular plasmid distribution and transport. Such computational models will allow plasmid inheritance, stability, and intracellular distribution to be studied with much greater realism across different plasmids, environments, and selective pressures. This may help resolve broader questions about how multi-copy plasmids persist despite the costs and instabilities associated with their maintenance [12, 17, 26, 30, 50–52].

## Materials and methods

### Model of plasmid replication in ColE1

The copy number control of ColE1 is regulated through the inhibition of a *cis*-acting RNA replication primer precursor, RNA II, by a *trans*-acting antisense RNA, called RNA I [53–55]. Transcription of RNA II starts 555 base-pairs upstream of the origin of replication, *ori*, while RNA I is transcribed from the complementary strand of the RNA II coding region [53, 56, 57]. When the transcription of RNA II enters a window approximately extending from bases 110 to 360 in the RNA II coding region [58], RNA I may facilitate replication inhibition by associating with RNA II, thus forming a reversible initial “kissing” complex that eventually can be converted to a stable duplex. Copy number control for well-studied plasmid systems, like that of ColE1, is commonly modeled using the inhibitor-dilution copy number control model [12, 28, 29]

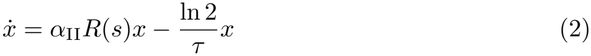

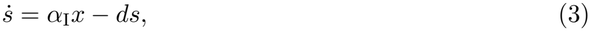

where *x* and *s* are the plasmid and RNA I concentrations, respectively. Eq. (3) describes the dynamics of the inhibitor, RNA I, concentration that is transcribed with the rate constant *α*_I_ and is degraded with rate constant *d*. Eq.(2) models plasmid replication and the dilution due to cell growth with division time *τ*. The replication rate is the product of RNA II transcription rate, *α*_II_, and *R*(*s*), the probability that RNA II during the process of priming escapes from RNA I attack and ultimately starts replication. The probability *R*(*s*) takes the functional form

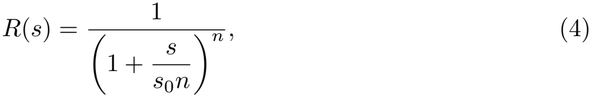

where *s*_0_ is the threshold RNA I concentration that is needed for effective inhibition of replication, and *n* is the maximal sensitivity of this probability to the concentration of RNA I. The replication probability (4) includes the limiting cases which are often described in literature: *n* = 1 for a limited sensitivity hyperbolic control, and *n → ∞* for a highly sensitive exponential control.

We translated the continuous model defined by Eqs. (2-3) into a discrete stochastic model that keeps track of the plasmid copy number *p* through the reaction

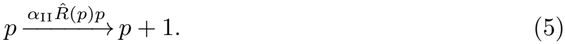

Eq. (5) models the rate of plasmid replication as the product of *α*_*II*_, the transcription rate of the replication preprimer RNA II, and the modified replication probability 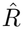 (*p*) which takes the form

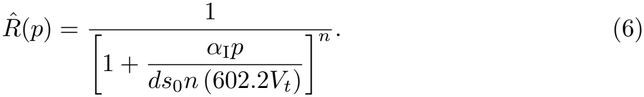

The probability given by Eq. (6) was obtained by assuming that RNA I concentration is in quasi-steady state, as supported by experimental results showing the rapid degradation of RNA I which leads to its concentration being nearly proportional to that of the plasmid ColE1 [29, 59]. Eq. (6) also takes into account the time evolution of cell volume thus making the reaction rate non-homogeneous. The factor of 602.2 comes from using Avogadro’s number to convert from concentration to copy number. The readers are referred to the Supporting Information for a detailed derivation and simulation, and a list of parameter values.

We inferred the parameters *n* and *s*_0_ by matching the reported plasmid copy numbers in [32] with the results of the stochastic model simulations using Approximate Bayesian Computation (ABC) [60] (See Supporting Information for the details of the inference and simulation process). The posterior samples for both parameters showed strong positive correlation, with the lower end of the samples for *n* approximately the same as the estimate given by Klumpp in [28] but with only around double of their *s*_0_ estimate.

### Stochastic model of plasmid clustering and segregation

Mathematical models of plasmid replication and segregation that account for the formation of plasmid clusters prior to cell division are few. In [26], an impeded segregation model was developed, where plasmids were spatially confined in the intracellular environment forming localized clusters that are immobile and incapable of diffusing to the opposite pole. Their model includes two transfer steps separated by a replication step that doubles the plasmid population. Our model describes replication throughout the cell cycle under copy-number feedback, together with explicit cluster formation, merging, shedding, and diffusion between the poles. This allows us to track inheritance over successive divisions and compare predicted inheritance ratios and observable cluster numbers with experimental measurements.

We constructed a model that accounts for localization and clustering effects in which plasmids can only interact with plasmids from the same region, i.e. the non-nucleoid regions around the two cell poles, and only free plasmids are allowed to transfer between regions. We use the following notation:

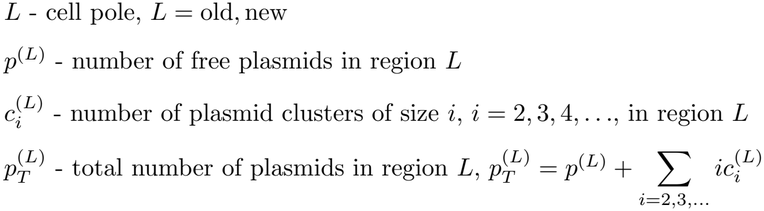

In a *single cell*, the following elementary processes are assumed to occur in either of the regions *L*:

1. *Replication*

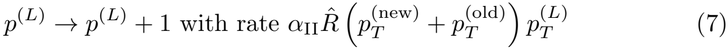

where *α*_II_ is the RNA II transcription rate and 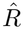 is the replication probability defined by Equation (6).
2. *Cluster Formation*

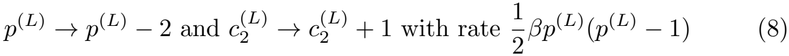

which describes the formation of a 2-cluster by the aggregation of two free plasmids.

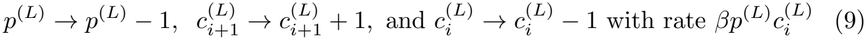

for each *i* = 2, 3, 4, …, which describes the growth of a cluster of size *i* by the recruitment of a free plasmid.

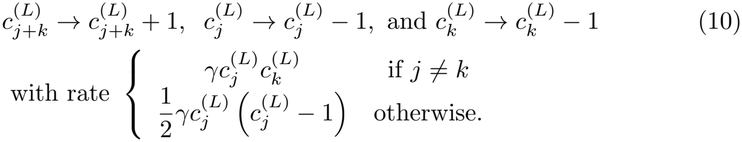

which describes the merging of any two clusters with sizes *j* and *k*, with *j*, *k* = 2, 3, 4, ….
3. *Plasmid Dissociation*

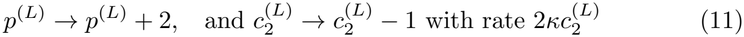

which describes the dissociation of a cluster of size 2 into two free plasmids.

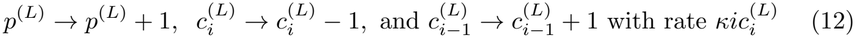

for each *i* = 3, 4, …, which allows the reduction in size of a cluster of size *i* by shedding a single plasmid.
4. *Plasmid Diffusion*

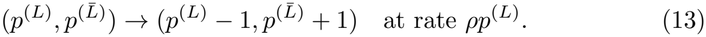

where 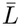 denotes the opposite pole, which describes the transfer of free plasmids between cell poles.

In our model, replication is not fully inhibited as the probability 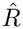 never reaches zero even for an extremely high plasmid copy number. A plasmid is not degraded and is retained in the cell until cell division, during which time it is segregated to the daughter cells. Hence, plasmid copy number control is mediated by two factors: (1) the replication control with rate 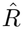, and (2) the division time, *τ*. In this model, clusters are initially formed as a plasmid pair through the process of *2-cluster formation*, and increase in size by the association of a single plasmid with an existing cluster through the process of *cluster growth* or the association of existing clusters through the process of *cluster combination*. Clusters do not break apart but instead decrease in size by shedding a single plasmid at a time through *plasmid shedding*. Clustered plasmids are localized, and only free plasmids are mobile and allowed to transfer between poles through the process of *plasmid crossing*. Once the cell cycle is completed, the plasmids are segregated to the daughter cells corresponding to the pole they are in at the time of division. All plasmids (free and clustered) from the corresponding pole of the mother cell are initialized at the old pole of the daughter cell.

### Model calibration

To make biologically relevant predictions, we calibrated the model parameters using published experimental data. We used previously estimated values of the replication parameters *α*_I_, *α*_II_, and *d* [28] for a generation time of 30 minutes. We could not reconcile previously reported values of *s*_0_ and *n* with experimental data. We therefore used Approximate Bayesian Computation – Markov Chain Monte Carlo (ABC-MCMC) [60] by matching model predictions to the observed mean copy number for ColE1-type plasmids in *E. coli* across different growth rates [32]. For inference of the replication parameters, the copy number at division obtained from simulated lineages is compared with the experimentally reported copy number. Since the cell-cycle stage of the cells contributing to the experimental measurement is unknown, the simulated copy number at division is used as a proxy for the copy number of a population snapshot. The joint posterior implies that a range of (*n, s*_0_) pairs reproduce experimentally observed mean copy numbers (Fig. 6A and B). In the following, we used *n* = 2.56, a value consistent with a previously reported estimate [28]. The relation between *n* and *s*_0_ is tight (See Fig 6A), with *s*_0_ = 0.034 *µ*M representing a point along the ridge of parameter combinations that yield comparable fits for our chosen value of *n*.

**Fig 6.**
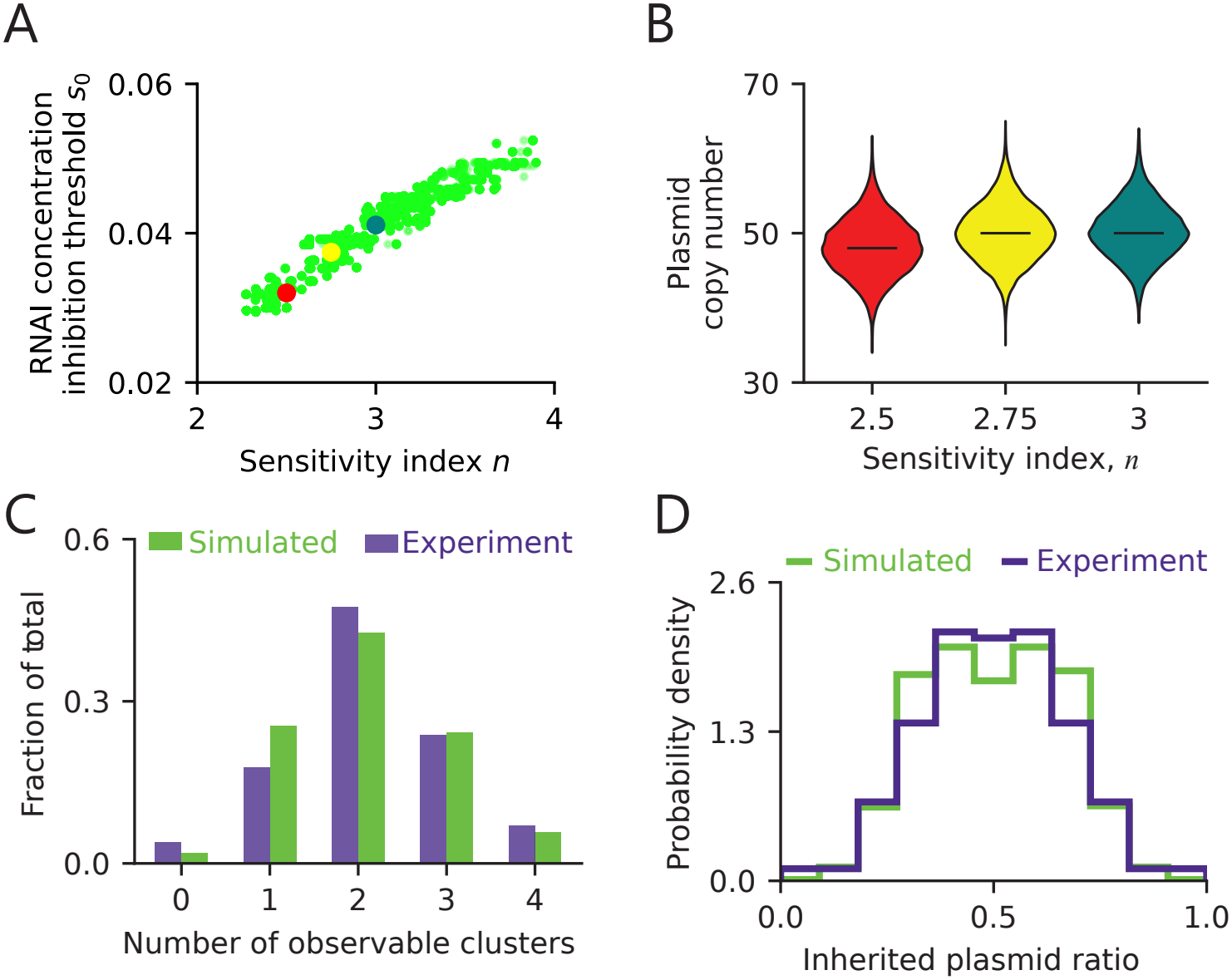
Fitting model parameters to reproduce experimentally observed plasmid inheritance, cluster formation patterns, and copy number dynamics. (A) Green points: samples from the joint posterior distribution of parameters *n* and *s*_0_, inferred using ABC-MCMC. Red, yellow, and teal points indicate (*n, s*_0_) pairs used in panel B. (B) Violin plots representing copy number distributions predicted by the simulation using three points from the joint posterior of *n* and *s*_0_ (colored dots in A). The mean copy numbers are 48 (red), 50 (yellow), and 50 (teal). (C) The distributions of the number of observable clusters across a population was also used to fit model parameters. Green: Population simulation using fitted parameter values. Purple: Experimental observations [23]. (D) The fraction of plasmids inherited by a daughter cell compared to the total number in the mother cell was used to independently verify the fitted parameters. Green: Population simulation results with parameter values obtained from the fit. Purple: Experimental observations [26].

We similarly used ABC-MCMC to infer the parameters governing cluster formation and dissociation. To do so, we fit the model parameters to the experimentally measured cluster size distribution [23] (Fig. 6C) using the cluster-size distribution at division obtained from simulated lineages as a proxy for the population snapshot. As an independent verification of the fitted model, we then used the fitted parameters to predict the fraction of plasmids inherited by one daughter cell relative to the total number of plasmids segregated between the two daughter cells at division, and compared this prediction with experimental measurements [26] (Fig. 6D). Based on the experimental observations reported in [24], we considered a cluster size of approximately 7 plasmids as a reference. However, a threshold of 5 plasmids per cluster was used to calculate the number of observable clusters, as this value provided the best fit to the experimental data (Fig.6C). Although the parameter posteriors remain broad, different parameter combinations yielded similar distributions of the number of plasmid clusters per cell at division. The parameter set used for the simulations throughout this study (*β*=0.015, *γ*=0.05, and *κ*=0.08) lies within the 95% highest density intervals of all three inferred posterior distributions (See Supporting Information for details). The data constrain *β* and *κ* more tightly than *γ*. In particular, the posterior distribution of *γ* is truncated by the upper boundary of its prior (0.10; 95% highest density interval 0.016–0.099). Since the inference relied solely on the observed distribution of plasmid clusters, the available data do not constrain the upper range of *γ*. We discuss this limitation further in the Supporting Information. Simulations using this parameter set show a good match with the observed cluster distributions (Fig. 6C) and also reproduce plasmid inheritance patterns (Fig. 6D), which were not used in the inference. For the crossing rate, *ρ*, we used a value of 0.13 min^*−*1^. This kinetic parameter adapts the baseline crossing rate of 0.10 min^*−*1^ observed under standard growth conditions by Hsu and Chang [26] to accommodate the shorter generation times considered in this study. A table of parameter values that were fixed prior to parameter estimation can be found in Table S3. To confirm that these parameter values yield biologically relevant predictions, we verified that the model reproduces the observed spatial and temporal dynamics of ColE1-derived plasmids at the single-cell level. In particular, the predicted pole-to-pole distribution (Fig. 2A) matches experimental measurements. This agreement validates our choice of model parameters.

### Estimation of plasmid loss probability

To estimate the probability of plasmid loss along a lineage at each generation, one daughter cell was randomly chosen to continue the lineage. The parent cell’s state at one of the poles was chosen as the initial condition at the old pole of the daughter cell. Plasmid loss was recorded when all plasmids were inherited by one daughter, leaving the other daughter without plasmids. A Bayesian approach was used to estimate the probability of plasmid loss *p* by modeling the observed number of generations until loss as a geometric random variable with a conjugate Beta prior, yielding a Beta posterior distribution for *p*. Unlike the fluctuation-based assay of Lau et al. [33], our approach uses the generations to plasmid loss observed in individual lineages rather than a binary loss/no-loss outcome across replicate cultures. Details of the Bayesian estimation procedure are provided in the Supporting Information.

In the absence of clustering (purple in Fig. 4B), direct estimation of the loss probability *p* from stochastic simulations of the full model was not computationally feasible because plasmid loss is a rare event. Instead, we estimated *p* using the corresponding binomial segregation model for which the probability of loss at a division with *N* plasmids is 2^1*−N*^. The theoretical prediction shown in Fig. 4B was obtained by averaging this probability over the simulated pre-division copy numbers. To justify this approximation, we considered a coarse-grained continuous-time Markov model describing the redistribution of plasmids between the two prospective daughter-cell compartments.

Let *X*(*t*) denote the number of plasmids occupying one compartment at time *t*. If total plasmid copy number is fixed at *N*, the state space of this process is {0, 1, …, *N}*. Individual plasmids are assumed to move independently between the two compartments at rate *ρ* = 0.13 min^*−*1^. Consequently, when the process is in state *i*, transitions to state *i* + 1 occur at rate (*N − i*)*ρ*, corresponding to one of the *N− i* plasmids entering the compartment, while transitions to state *i−* 1 occur at rate *iρ*, corresponding to one of the *i* plasmids leaving the compartment. The stationary distribution of this birth-death process is the binomial distribution,

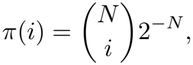

which coincides with the segregation model employed here. The relaxation time of the coarse-grained Markov process was estimated from the second-largest eigenvalue of its transition operator. For *ρ* = 0.13 min^*−*1^, the relaxation time is approximately 3.85 min, which is substantially shorter than the cell division times considered in this study, all of which are at least 24 min. Therefore, the plasmid occupancy distribution is expected to be effectively at its stationary distribution before cell division, providing a theoretical justification for replacing explicit simulations of the no-clustering model with the binomial segregation model when estimating the probability of plasmid loss in the no-clustering case.

### Derivation of the ordinary differential equation model of plasmid asymmetry

We started with a full four-dimensional system of ODEs for free and bound plasmids in each pole and used them to derive the ODE for plasmid asymmetry, Eq. (1). An analysis of this equation reveals the mechanisms that determine the timescale of plasmid equilibration between the two poles, showing that clustering reduces the number of free plasmids available to cross and thus reduces the effective plasmid crossing rate. Therefore, due to clustering, the equilibration timescale is comparable to the lifetime of the cells. Shorter division times thus cut the equilibration process short, and this increased plasmid asymmetry makes plasmid loss more likely.

We begin with four state variables: the mean number of free plasmids in the old pole, *f*_o_, and in the new pole, *f*_n_, and the mean number of plasmids that are part of a cluster in the old pole, *b*_o_, and in the new pole, *b*_n_. In this model we assume that plasmids are not replicated, however the main result holds for a model including replication (See Supporting Information). Plasmids cross from one pole to the other at rate *ρ*, bind at rate *ν*, and unbind at rate *κ*, yielding the equations,

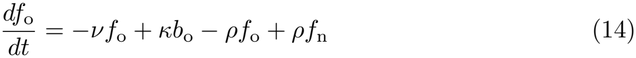

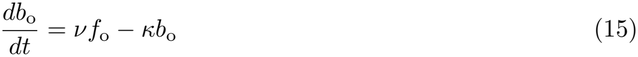

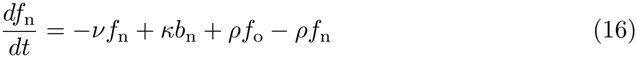

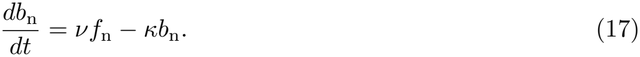

In our stochastic model, the clustering rates are nonlinear, but similar results hold when nonlinear clustering terms are incorporated into the ODE system (not shown). Because there is no replication, there is a conservation relation *f*_o_ + *b*_o_ + *f*_n_ + *b*_n_ = *N*. We set the clustering parameter equal to *ν* = *βN/*2, where *β* is the second order clustering rate in the simulation, in order to match the linear ODE model as closely as possible to the simulation. The parameters *κ* and *ρ* are the same value as in the simulation. A schematic of the ODE model is depicted in Fig. 4D.

Because we are interested in the asymmetry between the number of plasmids in each pole, we defined the quantity

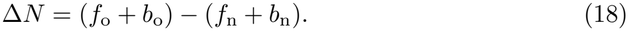

Since free plasmids are the ones that can cross, we used the ODE system (14) - (17) to derive differential equations for the asymmetry variables Δ*N* and Δ*f* = *f*_o_ *− f*_n_,

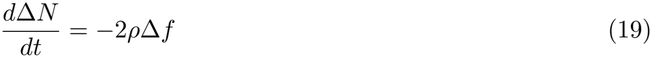

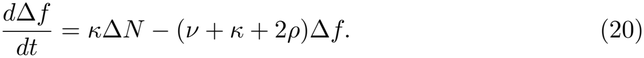

We can see numerically (Fig. 4E) and show analytically that Δ*f* equilibrates quickly compared to Δ*N*. Indeed, the eigenvalues of this system are

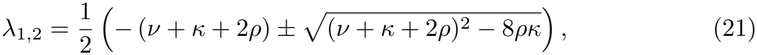

and plugging in parameter values *N* = 42, *β* = 0.015, *κ* = 0.08, and *ρ* = 0.13 to match the stochastic simulation yields *λ*_1_ = *−*0.033 and *λ*_2_ = *−*0.622. Thus after a short transient period, the system relaxes approximately exponentially with exponential time constant 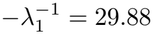 minutes. To easily interpret the decay rate of plasmid asymmetry Δ*N*, we assumed that Δ*f* is in quasi-steady state to find Δ*f* in terms of

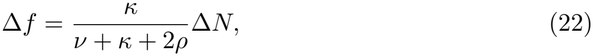

and use this to derive a single differential equation for Δ*N*,

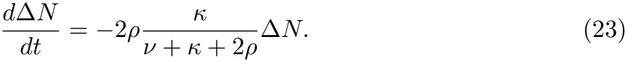

Eq. (23) tells us that the asymmetry decays approximately exponentially with rate 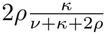. When we plug in the parameter values used in the simulation, this yields an exponential time constant of 31.49 minutes, which is within 5.4% of the exact slow eigenvalue of the two dimensional system. The formal quasi-steady state analysis to derive this equation is in the Supporting Information.

This timescale of approximately 30 minutes shows that, just before dividing, the new pole of the cell will have fewer plasmids on average than the old pole, because the system does not have time to reach equilibrium during cell lifetimes of 24 to 40 minutes. To understand how clustering influences this timescale, we will interpret Eq. (23). Eq. (22) indicates that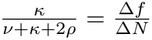, meaning that this factor is the proportion of the asymmetry between the two cell poles that is due to free plasmids. Therefore the asymmetry governed by Eq. (23) decays with rate determined by plasmid crossing (2*ρ*) scaled by the proportion of asymmetry held by free plasmids.

We can quantify this clustering-induced slowdown by noticing that when there are no bound plasmids and binding rate of 0 in the system, equations (14) - (17) reduce to

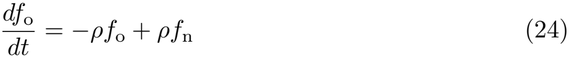

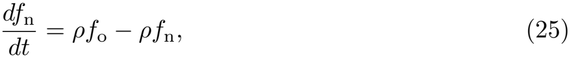

yielding the asymmetry equation

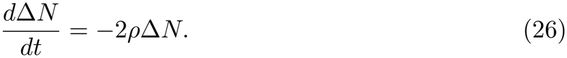

The inclusion of clustering results in the exponential decay rate being multiplied by a factor of 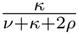, resulting in an equilibration time that is approximately 8 times slower for our parameter regime.

### Strains, plasmids and media

The experiments were performed in an *Escherichia coli* MG1655 strain, CG11, which is derived from the BioDesignER strain [61] and contains a constitutively expressed kanamycin resistance gene as well as a chloramphenicol resistance gene driven by a PhlF regulated promoter at Safe Site 1. The strain was constructed using a tandem selection-counterselection approach. A BioDesignER-GKX strain was used that contained a GKX counterselection cassette integrated at Safe Site 1. The GKX cassette encodes for a sfGFP-KanR fusion protein along with a cumate inducible cell lysis gene from phage Φ*X*174. The two antibiotic resistance genes were cloned into a custom genome integration vector that contains a 50-bp homology region to Safe Site 1 around the two gene expression cassettes (See Table S6) and AsiSI restriction sites flanking them. The plasmid was digested, the linear dsDNA was electroporated into BioDesignER-GKX and the cells were plated on LB supplemented with chloramphenicol and cumate to select for correct integrants. Successful knock in was then confirmed with colony PCR with primers that target the chloramphenicol resistance gene and the genomic context next to it.

All plasmids used in the experiments contain a ColE1 origin of replication as well as a constitutively expressed PhlF repressor tagged with an ssrA degradation tag to decrease its half-life [62] and ensure that repression on the PhlF promoter is quickly lifted upon plasmid loss. A full list of plasmids used is available in Table S6. To minimize the confounding effect of plasmid multimerization, the plasmids were run on a 0.75 % agarose gel and the monomer was extracted and transformed into the experiment strain.

Cells were grown in either LB media supplemented with 1% glucose and 20 *µg/ml* biotin (LBG), M9 media supplemented with 1% glucose and 0.2% casamino acids and 20 *µg/ml* biotin (M9GCA) or M9 media supplemented with 1% glucose and 20 *µg/ml* biotin (M9G) to correct for the biotin auxotrophy of the BioDesignER strain. While biotin is not necessary for growth in rich media like LB or M9GCA, we still added it for consistency between the different media.

### Growth assays

CG11 cells were transformed with the pCDG600 monomer and plated on LB agar supplemented with 100 *µg/ml* ampicillin and 50 *µg/ml* kanamycin. The next day colonies were picked in 5 replicates and grown in the LBG, M9GCA and M9G for 6 hours. Afterwards cells were diluted in fresh media (same media type as before) and 200 *µl* were pipetted into the wells of Costar 96-well Flat Clear Bottom Black polystyrene microplate (Corning 3904). The plate was then moved to a pre-warmed Tecan Spark Plate reader and OD was measured at 600nm every 10 minutes for 20 hours. The plate also contained media only wells for the three different media which were used to subtract the background absorbance of the media. The background subtracted curves were log transformed and linear regression was used to estimate growth rate during the exponential phase.

### Plasmid copy number measurements

CG11 cells were transformed with the pCDG600 monomer and plated on LB agar supplemented with 100 *µg/ml* ampicillin and 50 *µg/ml* kanamycin. The next day colonies were picked in triplicate and grown in the LBG, M9GCA and M9G for 16 hours. The next day, cells were diluted 1:1000 and grown until saturation at which point 2 ml were transferred to a tube and kept on ice until the slower growing cells reached the same OD. The cells were then washed twice with 0.1X PBS, resuspended in equal volume of DNAse free water and lysed by boiling at 95^*°*^*C* for 5 minutes. 1 *µl* of cell lysate was used in a 10 *µl* qPCR reaction using Maxima SYBR Green/ROX qPCR Master Mix (Thermo Fisher) according to manufacturer’s instructions. Previously described primers that amplify a region of the ampicillin resistance gene and the dxs gene in the genome were used to quantify plasmid copies relative to dxs gene copies [63]. We performed this measurement in stationary phase where there is no chromosome replication, which allows us to assume that there is exactly 1 copy of dxs per cell. The primers were used at a final concentration of 0.1*µM* and the program was: 95^*°*^*C* for 7 minutes, followed by 35 cycles of 95^*°*^*C* for 15 seconds, 54^*°*^*C* for 30 seconds and 72^*°*^*C* for 30 seconds, followed by fluorescence measurements at the end of the extension step. A Bio-Rad CFX96 qPCR system was used for the experiment and the relative copy number was calculated using the ΔΔ*C*_*t*_ method, assuming an efficiency of 96% for both primers [63]. We used the regression based method in CFX Manager to calculate the *C*_*t*_ for each sample and then averaged the two technical replicates for each biological replicate. Non template controls were run in parallel to ensure lack of contamination or nonspecific amplification and gel electrophoresis was performed at the end of the qPCR run to confirm that only a single product of the right size was amplified.

### Fluctuation based test for measuring plasmid loss rate

Strains were cultured for 16 - 18 hours in LBG or M9GCA or for 24 - 26 hours in M9G, supplemented with ampicillin until they reached saturation. The cultures were then diluted by a factor of 10^3^ into nonselective media and allowed to grow for 2 hours, after which ampicillin was added to a final concentration of 300 *µg/ml* and cells were allowed to grow for another 2 hours. We found that allowing the cells to recover and start growing before adding the ampicillin reduced the number of plasmid-free cells in the founding population, probably because of ampicillin’s bactericidal action in exponentially growing cells that have lost the plasmid (Fig. S14). The cells were then diluted by a factor of 10^5^ into the respective media supplemented with 10 *µg/ml* kanamycin to prevent contamination, but no ampicillin and 150 *µl* were pipetted in each well of a 96-well plate. In the case of the M9G experiment, we used a larger volume of 250 *µl* to account for the increased experiment duration due to slower growth and subsequent media evaporation. After filling the plate, 3 random wells were selected and used to estimate the CFUs present at the beginning of the experiment. While estimating the original population size is not crucial, it can inform whether the original seeding density was sufficiently high to ensure the absence of cell-free wells and sufficiently low to minimize the probability of having a plasmid-free cell in the population. The wells that were used to estimate CFUs were then filled again with 150 *µl* from the diluted culture and moved to a 37^*°*^*C* incubator with shaking (650 rpm, VWR). To minimize media evaporation during the experiment, the incubator was humidified by placing 2 open water reservoirs at the bottom shelf (approximately 90% Relative Humidity). To ensure that the founding population of each well didn’t contain plasmid-free cells, after 2 hours of growth we removed 50 *µl* from each well and added them to 96 well plates containing 450 *µl* of LB supplemented with 25 *µg/ml* chloramphenicol in each well. Since a very small number of divisions have occurred, we assumed that if a well grew, it contained a plasmid-free cell in the founding population and the entire well was discarded from further analysis. In the data presented here, there were no wells that had a plasmid-free cell in the founding population. The cells were grown for approximately 8.5, 9 and 18 hours for the LBG, M9GCA and M9G experiments respectively. To estimate the population sizes before the addition of chloramphenicol, 3 wells were sacrificed from each plate, were individually diluted and plated in LB agar plates supplemented with kanamycin. We found that variability in the measured population sizes was small (the coefficient of variation was between 5 and 16 %) and therefore 3 wells were sufficient for the estimation. We used the average of the three wells estimate the population size of each plate and their standard deviation to perform error propagation on the calculated probability of loss for each 96 well plate. 1 ml of LB containing 30 *µg/ml* of chloramphenicol was then added to each well for a final concentration of approximately 27 *µg/ml* of chloramphenicol, and allowed to grow overnight (approximately 16 hours). Wells in which at least one plasmid loss event occurred grew to saturation, whereas the ones without any loss event did not. The fraction of clear wells *p*_0_ was counted and the probability of loss was calculated as 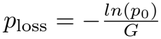, where G is the number of divisions that have occurred. The founding cell population is at least 4 orders of magnitude smaller than the final population, so the number of divisions, *G* = *CFU*_*final*_ *− CFU*_*founding*_, is approximately equal to the population size before adding chloramphenicol.

## Data Availability Statement

The experimental data and computer code used for the simulations, parameter estimation, and Bayesian analyses presented in this study are publicly available at GitHub: https://github.com/mvcortez/Plasmids.

## Acknowledgments

This work was supported by funding from the joint National Science Foundation and National Institutes of Health grant 1R01GM144959 (K.J., M.B. and O.I.) and National Science Foundation EFRI-OI grant 2515431 (M.B. and K.J.). A.M.A. was supported by a fellowship from the Gulf Coast Consortia, on the NLM Training Program in Biomedical Informatics and Data Science T15 LM007093. We thank Dr. James Chappell for the use of his Bio-Rad CFX96 system.

