## Supplementary Information for "Plasmid clustering slows redistribution driving a trade-off between growth and plasmid stability"


#### 1 Stochastic replication model

The ColE1 plasmid system is often described using the inhibitor–dilution copy number control model [1, 4, 5]:

$$
\begin{aligned}
\dot{x} &= \alpha_{\mathrm{II}} R(s) x - \frac{\ln 2}{\tau} x, \\
\dot{s} &= \alpha_{\mathrm{I}} x - d s,
\end{aligned}
$$

where $x$ and $s$ represent the concentrations of plasmids and RNA I, respectively. Here, $\tau$ denotes the generation time, $\alpha_{\mathrm{I}}$ and $\alpha_{\mathrm{II}}$ are the transcription rates of RNA I and RNA II, and $d$ is the degradation rate of RNA I. The replication probability is given by

$$
R(s) = \frac{1}{\left(1 + \dfrac{s}{s_0 n}\right)^n},
$$

with $s_0$ the threshold RNA I concentration required for effective inhibition of replication, and $n$ the maximal sensitivity of replication probability to RNA I.

To fit this framework into a stochastic description, we reformulated the model to explicitly track the plasmid copy number $p$ through the reaction

$$
p \xrightarrow{\alpha_{\mathrm{II}} \hat{R}(p) p} p + 1, \tag{S1}
$$

where replication occurs at a rate proportional to $\alpha_{\mathrm{II}}$, the transcription rate of RNA II, and to a modified replication probability $\hat{R}(p)$, which depends only on the number of plasmids.

To obtain $\hat{R}(p)$, we assumed RNA I concentration is at quasi–steady state, consistent with experiments showing that RNA I is rapidly degraded and thus remains nearly proportional to plasmid abundance [4, 6]. At steady state,

$$
s^{\mathrm{QSS}} = \frac{\alpha_{\mathrm{I}} x}{d}.
$$

Since $x$ is measured as a concentration (in $\mu$M), we converted it to molecule counts using the relation $1\,\mu\mathrm{M} \approx 602.2\,\mathrm{molecules}/\mu\mathrm{m}^3$. This gives

$$
p = 602.2\, x\, V_t,
$$

where $V_t$ is the cell volume at time $t$ (in $\mu\mathrm{m}^3$). Hence we have

$$
\hat{R}(p) = \frac{1}{\left[1 + \dfrac{\alpha_{\mathrm{I}} p}{d\, s_0 n\, (602.2 V_t)}\right]^n}. \tag{S2}
$$

Since Eq. (S2) takes into account the time evolution of cell volume, the resulting reaction hazard is inhomogeneous. We discuss in the next section how we simulated this inhomogeneous process.

### 2 Simulation of the inhomogeneous Markov process

Biochemical systems are typically represented as reaction networks that capture the interactions among chemical species. Such a network describes the dynamics of $u$ species, $Y_1, Y_2, \ldots, Y_u$, within a fixed volume, through a set of $m$ chemical reactions, $R_1, R_2, \ldots, R_m$. A generic reaction $R_k$ can be written as

$$R_k :\ p_{k1}Y_1 + p_{k2}Y_2 + \ldots + p_{ku}Y_u \ \ \rightarrow \ \ q_{k1}Y_1 + q_{k2}Y_2 + \ldots + q_{ku}Y_u,$$

where $p_{kj}$ and $q_{kj}$ are the stoichiometric coefficients of species $Y_j$ as a reactant and product, respectively, in reaction $k$.

Let $Y(t)$ denote the vector of molecular counts of all species at time $t$. Each reaction $R_k$ is characterized by a reaction rate parameter $\theta_k$ and an associated hazard function $h_k(Y(t))$, which depends on $\theta_k$ and the current state $Y(t)$. If $\theta_k$ is constant, then over a sufficiently small interval $(t, t+\tau]$ where $y(t)$ remains unchanged, the hazard $h_k(Y(t))$ is time-independent. In this case, the probability that reaction $R_k$ fires within $(t, t+\tau]$ is proportional to $h_k(Y(t))\tau$. When reaction $R_k$ fires, the system updates through a reaction vector $v_k$, and the new system state is $Y(t+\tau) = Y(t) + v_k$. Such a system is a continuous-time Markov Chain and can be simulated using the Gillespie algorithm [7].

When the reaction rate $\theta_k$ is a time-dependent function, the hazard for reaction $R_k$, which we explicitly write as $h_k(Y(t), t)$, is called time-inhomogeneous as it depends not only on the state vector $Y(t)$ but also on time. The simulation of inhomogeneous processes requires a different treatment from the usual Gillespie Algorithm. The Inhomogeneous First Reaction Method is a direct extension of Gillespie's First Reaction Method [9], where exponential waiting times are replaced by solving integrated hazard equations, as formalized in the context of time-dependent propensities by Anderson [8].

**Algorithm 1** Inhomogeneous First Reaction Method

1: Initialize time $t \leftarrow 0$, state $Y \leftarrow y$
2: **while** $t < t_{\max}$ **do**
3:     **for** $j = 1, \ldots, m$ **do**
4:         Generate $r_j \sim U(0, 1)$
5:         Solve for $\tau_j$ from

$$\int_t^{t+\tau_j} h_j(Y, s)\, ds = -\ln(r_j)$$

6:     **end for**
7:     Select $j^* = \arg\min_j\{\tau_j\}$, set $\tau = \tau_{j^*}$
8:     **if** $t + \tau \geq t_{\max}$ **then**
9:         Set $t \leftarrow t_{\max}$
10:         **break**
11:     **end if**
12:     Update $t \leftarrow t + \tau$
13:     Update state $Y \leftarrow Y + v_{j^*}$
14: **end while**

Note that line 5 of Algorithm 1 requires solving for $\tau_j$ from an integral equation. This step may become both analytically and computationally tedious when the time-inhomogeneous hazard $h_k(Y(t), t)$ has a complex functional form. In our model, the hazard for replication is given by

$$h(p, t) = \alpha_{\mathrm{II}} \hat{R}(p) p = \alpha_{\mathrm{II}} \frac{p}{\left[1 + \dfrac{\alpha_{\mathrm{I}} p}{d\, s_0 n\, (602.2 V_t)}\right]^n}, \tag{S3}$$

where $V_t = V_0 \exp(\mu t)$, $V_0$ is the initial cell volume (in $\mu m^3$), and $\mu$ is the cell growth rate.

In order to reduce computational effort, we linearized the hazard (S3) on the interval $(t_0, t_0 + \tau]$ as

$$\hat{h}(p, t) = h(p, t_0) + \frac{\partial h(p, t_0)}{\partial t}(t - t_0).$$

Here, it is understood that $t_0$ is not necessarily the start of the simulation, but is the current time of the system. It is easy to verify that $\dfrac{\partial h(p,t)}{\partial t} = \dfrac{\alpha_{\mathrm{I}}\alpha_{\mathrm{II}}p^2 r}{602.2ds_0V_t}\left[1 + \dfrac{\alpha_{\mathrm{I}}p}{d\,s_0n\,(602.2V_t)}\right]^{-(n+1)}$. With this linearization, the integral equation $\displaystyle\int_{t_0}^{t_0+\tau_j} \hat{h}_j(Y,s)\,ds = -\ln(r_j)$ simplifies into a quadratic equation in $\tau_j$ whose positive solution always exists and is given by

$$\tau_j = \frac{-h_j(p,t_0) + \sqrt{(h_j(p,t_0))^2 - 2\dfrac{\partial h(p,t_0)}{\partial t}\ln(r_j)}}{\dfrac{\partial h(p,t_0)}{\partial t}}.$$

To test the accuracy of this approximation, we performed simulations using the exact and approximate hazards and compared the distribution of copy numbers (Fig. **S1**). The resulting distributions are extremely similar as confirmed by a Two-sample Kolmogorov-Smirnov test (p=0.996), indicating that there is no evidence to reject that the two sets of samples come from the same distribution.

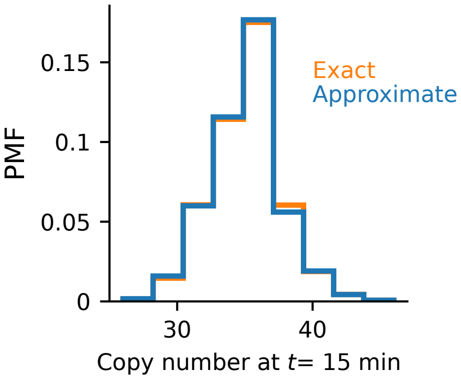


**Fig. S1**: **Comparison between simulations using the exact and linearized hazards.** We simulated the replication model with parameters $n = 2.56$, $s_0 = 0.034$, $T = 30$, $\alpha_{\mathrm{I}} = 15.8$, $\alpha_{\mathrm{II}} = 2.17$, $d = 1.26$, $\mu = \dfrac{\ln 2}{T}$, and $V_0 = 1.2$. The distributions of plasmid copy number at an intermediate time of 15 minutes are nearly identical.

### 3 Inference of replication parameters

The replication probability presented in Section 1 has the parameters $n$ and $s_0$, which respectively represent the response sensitivity of replication to the presence of RNA I and the threshold concentration of RNA I to activate the response.

We inferred these parameters by matching the result of single-cell simulations to the reported plasmid copy number found on cells growing across different conditions [2]. We employed a Gibbs type classical ABC-MCMC [3] algorithm to obtain samples from the marginal posterior distribution of both parameters. To keep the process simple, We assigned uniform priors to both parameters, with $n \sim U[1,5]$ and $s_0 \sim U[0,1]$. At each step $k$, we obtained samples $n^{(k)}$ and $s_0^{(k)}$ following the algorithm below. Denote the priors by $\pi(n)$ and $\pi(s_0)$.

1. Initialize $n^{(0)} = 2.5$ and $s_0^{(0)} = 0.03$.

2. At each iteration $k$:

(a) Generate initial conditions for each growth condition. For each condition $j$, sample the division time $d_t^{(j)}$ from a Gaussian distribution with mean $\tau_j$ and standard deviation 1. Generate the initial copy number $x_0^{(j)}$ as $x_0^{(j)} = \left\lfloor \frac{p_{\text{report}}^{(j)}}{2} \right\rfloor + Z_1 - Z_2$, where $Z_1$ and $Z_2$ are independently sampled from a Poisson distribution with mean 1. Repeat the sampling until $x_0^{(j)} \geq 0$.

(b) Sample a candidate $n^*$ from a truncated Gaussian proposal distribution $q_n$, with mean $n^{(k-1)}$ and standard deviation $\sigma_n = 0.05$, restricted to the interval $[1, 5]$.

(c) For each growth condition, simulate the replication process using the algorithm presented in Section 2, with $s_0 = s_0^{(k-1)}$ and $n = n^*$ as parameters. Use the initial conditions generated in Step 2(a) and record the final copy numbers to obtain a vector of simulations, $p_{\text{sim}}$.

(d) Compare the simulated copy numbers with the reported copy numbers, $p_{\text{report}}$. If

$$\frac{1}{m} \sum_{j=1}^{m} \left| p_{\text{sim}}^{(j)} - p_{\text{report}}^{(j)} \right| < \epsilon,$$

where $m$ is the number of growth conditions and $\epsilon = 1$, accept $n^*$ with probability

$$\alpha_n = \min \left\{ 1, \frac{\pi(n^*) q_n(n^{(k-1)} \mid n^*)}{\pi(n^{(k-1)}) q_n(n^* \mid n^{(k-1)})} \right\}.$$

Otherwise, retain the previous value. Thus, if the candidate is accepted, set $n^{(k)} = n^*$; otherwise, set $n^{(k)} = n^{(k-1)}$.

(e) Sample a candidate $s_0^*$ from a truncated Gaussian proposal distribution $q_s$, with mean $s_0^{(k-1)}$ and standard deviation $\sigma_s = 0.005$, restricted to the interval $[0, 1]$.

(f) For each growth condition, simulate the replication process using the algorithm presented in Section 2, with $s_0 = s_0^*$ and $n = n^{(k)}$ as parameters. Use the same initial conditions generated in Step 2(a) and record the final copy numbers to obtain a vector of simulations, $p_{\text{sim}}$.

(g) If

$$\frac{1}{m} \sum_{j=1}^{m} \left| p_{\text{sim}}^{(j)} - p_{\text{report}}^{(j)} \right| < \epsilon,$$

accept $s_0^*$ with probability

$$\alpha_{s_0} = \min \left\{ 1, \frac{\pi(s_0^*) q_s(s_0^{(k-1)} \mid s_0^*)}{\pi(s_0^{(k-1)}) q_s(s_0^* \mid s_0^{(k-1)})} \right\}.$$

Otherwise, retain the previous value. Thus, if the candidate is accepted, set $s_0^{(k)} = s_0^*$; otherwise, set $s_0^{(k)} = s_0^{(k-1)}$.

3. Repeat Step 2 until $k = 50000$.

### 4 Inference of clustering mechanism parameters

The clustering model describes the intracellular dynamics of plasmids that localize near the poles of a bacterial cell. Experimental observations reported by Yao et al. [10] show that plasmids form discrete clusters whose sizes vary between cells. To calibrate the model, the results of stochastic simulations were matched to the experimentally observed distributions of the number of observable clusters across a population reported in [10].

The clustering dynamics are governed by three parameters: $\beta$, the rate of plasmid recruitment to clusters and duplex formation; $\gamma$, the rate of cluster–cluster combination; and $\kappa$, the rate of plasmid shedding from clusters. Because the stochastic model does not admit a tractable likelihood function, parameter inference was performed using Approximate Bayesian Computation (ABC). In this framework, simulated data generated under candidate parameter values are compared with experimental observations through a distance function applied to summary statistics of the data. For each simulated lineage, the number of large clusters in each cell is recorded, where clusters larger than a fixed threshold are counted. Here, a simulated lineage is composed of 100 generations starting from an initial cell with all plasmids free.

Let $\mathbf{d}_{obs}$ denote the experimentally observed distribution of plasmid cluster sizes and let $\mathbf{d}_{sim}$ denote the corresponding distribution obtained from simulation. The discrepancy between these distributions is quantified using the Kullback–Leibler divergence

$$D_{KL}(\mathbf{d}_{sim} \parallel \mathbf{d}_{obs}) = \sum_i d_{sim,i} \log\left(\frac{d_{sim,i}}{d_{obs,i}}\right).$$

A proposed parameter value is accepted if this divergence is smaller than a prescribed tolerance $\varepsilon$, indicating that the simulated cluster-size distribution is sufficiently close to that observed experimentally. The parameters $\beta$, $\gamma$, and $\kappa$ are updated sequentially using random-walk proposals. The following procedure generates approximate posterior samples using a tolerance of $\varepsilon = 0.05$ and a cluster-size threshold of 5.

1. Initialize parameters $\beta_0$, $\gamma_0$, and $\kappa_0$. Choose tolerance $\varepsilon$ and number of iterations $L$.

2. For $i = 0, 1, \ldots, L - 1$, perform the following updates:

   (a) **Update** $\beta$

      i. Propose $\beta^* \sim \mathcal{N}(\beta_i, \sigma_\beta^2)$ subject to $\beta_{\min} < \beta^* < \beta_{\max}$.

      ii. Simulate a plasmid lineage using parameters $(\beta^*, \gamma_i, \kappa_i)$.

      iii. Compute the simulated cluster distribution $\mathbf{d}_{sim}$.

      iv. Compute $D_{KL}(\mathbf{d}_{sim} \parallel \mathbf{d}_{obs})$.

      v. If $D_{KL} < \varepsilon$, set $\beta_{i+1} = \beta^*$; otherwise set $\beta_{i+1} = \beta_i$.

   (b) **Update** $\gamma$

      i. Propose $\gamma^* \sim \mathcal{N}(\gamma_i, \sigma_\gamma^2)$ subject to $\gamma_{\min} < \gamma^* < \gamma_{\max}$.

      ii. Simulate a lineage with parameters $(\beta_{i+1}, \gamma^*, \kappa_i)$.

      iii. Compute the simulated cluster distribution $\mathbf{d}_{sim}$.

      iv. Compute $D_{KL}(\mathbf{d}_{sim} \parallel \mathbf{d}_{obs})$.

      v. If $D_{KL} < \varepsilon$, set $\gamma_{i+1} = \gamma^*$; otherwise set $\gamma_{i+1} = \gamma_i$.

   (c) **Update** $\kappa$

      i. Propose $\kappa^* \sim \mathcal{N}(\kappa_i, \sigma_\kappa^2)$ subject to $\kappa_{\min} < \kappa^* < \kappa_{\max}$.

      ii. Simulate a lineage with parameters $(\beta_{i+1}, \gamma_{i+1}, \kappa^*)$.

      iii. Compute the simulated cluster distribution $\mathbf{d}_{sim}$.

      iv. Compute $D_{KL}(\mathbf{d}_{sim} \parallel \mathbf{d}_{obs})$.

      v. If $D_{KL} < \varepsilon$, set $\kappa_{i+1} = \kappa^*$; otherwise set $\kappa_{i+1} = \kappa_i$.

3. After $L$ iterations, return the sequences

$$\{\beta_i, \gamma_i, \kappa_i\}_{i=1}^{L}.$$

Table **S1** lists the parameter bounds. Since Gaussian proposals outside these bounds were resampled, the proposal distribution is effectively a truncated Normal. The posterior samples are seen in Fig. **S2**.

Approximate Bayesian computation yielded posterior distributions that narrowed the parameter space relative to the specified uniform priors (bounds in Table **S1**). The inferred value of $\beta$ was relatively well constrained, with a 95% highest density interval (HDI) of [0.0081, 0.0223], compared with its prior range of [0, 0.03]. In contrast, the posteriors for $\gamma$ (95% HDI: [0.0157, 0.0991]) and $\kappa$ (95% HDI: [0.0297, 0.0937]) remained broader, indicating greater uncertainty in these parameters. The parameter values used for the simulations throughout this study ($\beta$=0.015, $\gamma$=0.05, and $\kappa$=0.08) all lie within their respective 95% HDIs, indicating that the representative parameter set is consistent with the region of parameter space supported by the ABC posterior. The comparatively broader posterior distributions for $\gamma$ and $\kappa$ suggest that multiple parameter values are capable of reproducing the observed data, reflecting limited practical identifiability rather than a lack of model fit.

| Parameter | Minimum Value | Maximum Value | Proposal Variance |
| --- | --- | --- | --- |
| $\beta$ | 0 | 0.03 | $10^{-6}$ |
| $\gamma$ | 0 | 0.10 | $10^{-6}$ |
| $\kappa$ | 0 | 0.10 | $10^{-6}$ |

**Table S1**: Bounds and proposal variances used in the random-walk updates of the ABC inference procedure. Proposed parameter values outside the specified bounds were rejected and resampled.

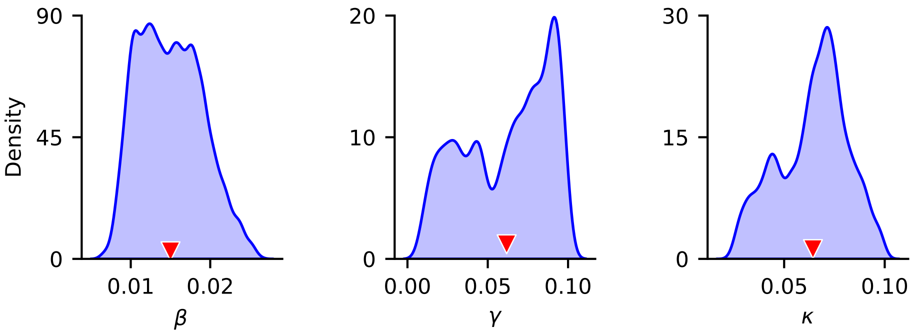


**Fig. S2**: **Posterior distributions of clustering parameters.** Posterior densities for $\beta$, $\gamma$, and $\kappa$ obtained via ABC, with uniform priors (Table **S1**). Red triangles indicate the posterior means: $\beta = 0.015$, $\gamma = 0.062$, $\kappa = 0.064$.

The posterior distribution of $\gamma$ is truncated by the upper boundary of its prior support, i.e. 0.10, with the upper limit of its 95% highest density interval reaching 0.0991. The available data therefore do not constrain the upper range of this parameter. The ABC inference compared the observed distribution of the number of plasmid clusters per cell with that of simulated cells at division, without time-resolved observations of cluster dynamics. Consequently, the inference constrains the distribution of clusters rather than the rates at which clusters form, merge, and dissociate. Different parameter combinations may therefore produce similar cluster distributions despite exhibiting different underlying dynamics. Hence, properties not explicitly constrained by the ABC fitting, such as plasmid-loss probability, may differ across these combinations.

To examine the sensitivity of plasmid-loss probability to the parameter $\gamma$, we compared two values: the baseline value of $\gamma = 0.05$ and an increased value of $\gamma = 0.0991$, corresponding approximately to the upper limit of its 95% posterior HDI obtained from the parameter estimation. The comparison was performed under the four conditions defined by generation times of $\tau = 24$ and $\tau = 40$ min and high and low copy number conditions (52 and 47 copies, respectively). To generate the copy number conditions, we varied the RNA I concentration threshold parameter $s_0$ (see Table **S4**), while other replication parameters were kept fixed at their corresponding values for each condition.

For each condition and each value of $\gamma$, the plasmid-loss probability was assigned a $\mathrm{Beta}(1, 1)$ prior, and the corresponding posterior distribution was obtained using the simulation data. Let $p_{\tau,C}^{(\gamma)}$ denote the plasmid-loss probability for generation time $\tau$, copy number condition $C \in \{H = 52, L = 47\}$, and parameter value $\gamma$. We quantified the effect of increasing $\gamma$ using the fold change

$$R_{\tau,C}^{(\gamma)} = \frac{p_{\tau,C}^{(0.0991)}}{p_{\tau,C}^{(0.05)}}.$$

A fold change below one indicates a decrease in plasmid loss probability when $\gamma$ is increased, whereas a value above one indicates an increase. The corresponding percentage change was calculated as $100(R_{\tau,C}^{(\gamma)} - 1)$. Uncertainty in the fold changes was quantified by calculating the ratios directly from posterior samples of the loss probabilities rather than from their posterior summaries. For each posterior draw, the fold change was calculated for each of the four conditions. We then obtained the posterior mean and 95% highest density interval (HDI) of each fold-change distribution. We also calculated $\Pr(R_{\tau,C}^{(\gamma)} < 1 \mid \text{data})$, which represents the posterior probability that plasmid-loss probability decreases when $\gamma$ is increased.

**Table S2**: Bayesian sensitivity analysis of plasmid-loss probabilities to an increase in $\gamma$ from 0.05 to 0.0991. Fold changes below one indicate a decrease in plasmid-loss probability.

| Condition | Posterior mean | 95% HDI | $\Pr(R_{\tau,C}^{(\gamma)} < 1 \mid \text{data})$ |
| --- | --- | --- | --- |
| $\tau = 24$, high copy | 0.8005 | [0.5907, 1.0244] | 0.9525 |
| $\tau = 24$, low copy | 0.9170 | [0.6720, 1.1757] | 0.7532 |
| $\tau = 40$, high copy | 0.7325 | [0.5365, 0.9390] | 0.9885 |
| $\tau = 40$, low copy | 0.6612 | [0.4816, 0.8548] | 0.9982 |

The posterior mean fold changes were below one across all four conditions, indicating a general tendency toward lower plasmid loss probabilities at the increased value of $\gamma$ (see Table **S2**). The estimated mean reductions ranged from approximately 8% to 34%. However, the strength of the evidence varied with generation time. For $\tau = 24$ min, the 95% HDI intervals included one, indicating uncertainty about the direction of the change. In contrast, for $\tau = 40$ min, both copy number conditions exhibited 95% HDI intervals entirely below one, with posterior probabilities of a decrease of 0.9885 and 0.9982 for the high and low copy number conditions, respectively.

The estimated reductions also differed between copy number conditions. At $\tau = 24$ min, the reduction was greater under high copy number, whereas at $\tau = 40$ min, it was greater under low copy number. Thus, no consistent pattern with respect to copy number was observed. Overall, the results suggest that increasing $\gamma$ is associated with a tendency toward reduced plasmid loss, with this effect more clearly supported at the longer generation time.

Importantly, the lower plasmid-loss probability in the longer-generation-time condition was retained when comparing the two experimentally relevant conditions: $\tau = 24$ min with 52 copies and $\tau = 40$ min with 47 copies. At $\gamma = 0.05$, the posterior mean loss probability decreased from $7.82 \times 10^{-7}$ to $4.42 \times 10^{-7}$. This decrease was also observed at $\gamma = 0.0991$, for which the corresponding posterior means were $6.20 \times 10^{-7}$ and $2.89 \times 10^{-7}$, respectively. Thus, the lower plasmid-loss probability in the $\tau = 40$, 47-copy condition persisted across the two values of $\gamma$ examined.

### 5 Parameters used in the stochastic model

**Table S3**: Model parameters fixed prior to parameter estimation

| **Symbol** | **Meaning** | **Doubling Time [min]** | | | | **Source** |
|---|---|---|---|---|---|---|
| | | **24** | **30** | **40** | **60** | |
| $\alpha_{\mathrm{I}}$ | Transcription rate of RNA I [$\mathrm{min}^{-1}$] | 15.2 | 15.8 | 14.5 | 11.35 | [1] |
| $\alpha_{\mathrm{II}}$ | Transcription rate of RNA II [$\mathrm{min}^{-1}$] | 1.49 | 2.17 | 2.84 | 2.73 | [1] |
| $d$ | Degradation rate of RNA I [$\mathrm{min}^{-1}$] | 1.26 | 1.26 | 1.26 | 1.26 | [1] |
| $V_0$ | Initial cell volume [$\mu\mathrm{m}^3$] | 1.6 | 1.2 | 0.8 | 0.48 | [1] |

### 6 Estimating the probability of loss

We performed lineage simulations of the full model, which includes replication and clustering-mediated segregation. For each simulation, we recorded the number of generations until plasmid loss occurred in one of the daughter cells. At each generation, one daughter cell was chosen at random, and plasmid dynamics were simulated using the final state of the parent cell, specifically, the state at one of the cell poles as the initial condition.

We took a Bayesian approach to estimate the probability of plasmid loss. Consider the observations $k_i$, denoting the number of generations until plasmid loss occurred, for $i = 1, 2, \ldots, M$. If we let $p_{loss}$ be the probability of losing the plasmid at the end of a single generation, then the observation $k_i$ can be thought of as a geometric random number following the distribution $\mathrm{Geom}(p_{loss})$. This leads to a likelihood function for $p_{loss}$ with form

$$L\left(p_{loss}\right) = \prod_{i=1}^{M} \left(1 - p_{loss}\right)^{k_i - 1} p_{loss}.$$

We set a conjugate Beta prior, $\mathrm{Beta}(a, b)$ on $p_{loss}$, to have the posterior distribution

$$\pi\left(p_{loss} \,\middle|\, \{k_i\}_{i=1}^{M}\right) = \mathrm{Beta}\left(a + M, b + \sum_{i=1}^{M} (k_i - 1)\right).$$

### 7 Quasi-steady state reduction of ODE model

To perform quasi-steady state analysis on the equations

$$\frac{d\Delta N}{dt} = -2\rho\Delta f \tag{S4}$$

$$\frac{d\Delta f}{dt} = \kappa\Delta N - (\nu + \kappa + 2\rho)\Delta f, \tag{S5}$$

we first nondimensionalized by rescaling time $\tau = Bt$, where $B = \nu + \kappa + 2\rho$. This yields the equations

$$\frac{d\Delta N}{d\tau} = -\frac{2\rho}{B}\Delta f \tag{S6}$$

$$\frac{d\Delta f}{d\tau} = \frac{\kappa}{B}\Delta N - \Delta f. \tag{S7}$$

We assumed $\epsilon = \frac{2\rho}{B} \ll 1$. Then $\Delta N$ is the slow variable and $\Delta f$ is the fast variable. If we let $s = \epsilon\tau$, then we get the slow system

$$\frac{d\Delta N}{ds} = -\Delta f \tag{S8}$$

$$\epsilon\frac{d\Delta f}{ds} = \frac{\kappa}{B}\Delta N - \Delta f. \tag{S9}$$

Let $\epsilon \to 0$ to obtain the critical manifold: $\Delta f^* = \frac{\kappa}{B} \Delta N$. The slow dynamics are then

$$\frac{d\Delta N}{ds} = -\frac{\kappa}{B} \Delta N. \tag{S10}$$

For our parameter values of $\nu = \beta N/2 = 0.015 \times 21 = 0.315$, $\kappa = 0.08$, and $\rho = 0.13$, we have $\frac{2\rho}{B} \approx 0.40$. Though this is not an extreme separation of timescales, this yielded an accurate approximation of the asymmetry decay rate after an initial transient.

### 8 ODE model with replication

We extended the ODE model to have replication, and kept the mechanism as similar as possible to our full simulation.

The replication ODEs have an additional term representing free and clustered plasmids both producing new free plasmids in their respective poles, at a rate that depends on the total number of plasmids in the cell:

$$\frac{df_{\text{o}}}{dt} = -\nu f_{\text{o}} + \kappa b_{\text{o}} - \rho f_{\text{o}} + \rho f_{\text{n}} + R(f_{\text{o}} + b_{\text{o}} + f_{\text{n}} + b_{\text{n}})(f_{\text{o}} + b_{\text{o}}) \tag{S11}$$

$$\frac{db_{\text{o}}}{dt} = \nu f_{\text{o}} - \kappa b_{\text{o}} \tag{S12}$$

$$\frac{df_{\text{n}}}{dt} = -\nu f_{\text{n}} + \kappa b_{\text{n}} + \rho f_{\text{o}} - \rho f_{\text{n}} + R(f_{\text{o}} + b_{\text{o}} + f_{\text{n}} + b_{\text{n}})(f_{\text{n}} + b_{\text{n}}) \tag{S13}$$

$$\frac{db_{\text{n}}}{dt} = \nu f_{\text{n}} - \kappa b_{\text{n}}. \tag{S14}$$

The replication rate is

$$R(f_{\text{o}} + b_{\text{o}} + f_{\text{n}} + b_{\text{n}}) = \frac{\alpha_{\text{II}}}{\left(1 + \frac{\alpha_{\text{I}}}{d s_0 n 602.2 V}(f_{\text{o}} + b_{\text{o}} + f_{\text{n}} + b_{\text{n}})\right)^n}. \tag{S15}$$

In the full simulation, $V = V(t)$ represents the cell volume, and it grows exponentially so that at the end of its lifetime the cell has doubled in volume. In this model, we took $V$ to be $V = (V_0 + V_{\text{end}})/2 = \frac{3}{2} V_0$. Additionally, because the number of plasmids in each pole increases from an average of $N/2$ to $N$ over the cell lifetime, in this model we took the binding rate to be $\nu = \beta(\frac{3}{4} N)$. The parameter values are otherwise the same as those in the simulation.

In Figure S11, we compared the plasmid asymmetry as a function of time in the full simulation to that of the ODE model with replication. Though the trajectories do not exactly overlap, the ODE model approximates the full simulation well.

### 9 Bayesian cross-analysis of plasmid-loss probabilities

To examine the effects of generation time and copy number on plasmid loss probability, we compared four conditions defined by generation times of $\tau = 24$ and $\tau = 40$ min and high and low copy number conditions (52 and 47 copies, respectively). Let $p_{\tau,C}$ denote the plasmid loss probability for generation time $\tau$ and copy number condition $C \in \{H, L\}$, where $H$ and $L$ denote the high and low copy number conditions, respectively. For each condition, the plasmid loss probability was assigned a $\text{Beta}(1, 1)$ prior, from which the posterior distribution was obtained using the data from simulations.

Each cell with a given generation time was assigned the corresponding replication parameters listed in Table **S3**. To match plasmid copy numbers across generation times, we varied $s_0$ while keeping the remaining replication parameters fixed at their respective values for each generation time. The sensitivity parameter $n$ was kept at 2.56. The $s_0$ values used in each condition are listed in Table **S4**.

**Table S4**: Parameter $s_0$ used to match copy numbers for cells with different generation times.

| Division time $\tau$ | $s_0$ for 52 plasmid copies | $s_0$ for 47 plasmid copies |
| --- | --- | --- |
| $\tau = 24$ min | 0.0340 | 0.0306 |
| $\tau = 40$ min | 0.0378 | 0.0340 |

The effect of generation time was quantified separately for each copy number condition using the fold changes

$$R_C^{(\text{time})} = \frac{p_{24,C}}{p_{40,C}}, \qquad C \in \{H, L\}.$$

Similarly, the effect of copy number was quantified at each generation time using

$$R_\tau^{(\text{copy})} = \frac{p_{\tau,L}}{p_{\tau,H}}, \qquad \tau \in \{24, 40\}.$$

A fold change greater than one indicates a higher plasmid-loss probability in the numerator condition.

To assess whether the relative effect of generation time differed between the two copy number conditions, we defined the interaction ratio as

$$R_{\text{int}} = \frac{R_H^{(\text{time})}}{R_L^{(\text{time})}} = \frac{p_{24,H}/p_{40,H}}{p_{24,L}/p_{40,L}}.$$

An interaction ratio greater than one indicates a stronger relative generation-time effect under the high copy number condition, whereas a value below one indicates a stronger effect under the low-copy-number condition. A value of one indicates no interaction on the multiplicative scale.

We present in Fig. **S7** the posterior distributions of the fold changes for the effect of generation time and copy number to loss probability. Uncertainty in these fold changes was quantified by calculating the ratios directly from the posterior samples of the loss probabilities, rather than from their posterior summaries. For each joint posterior draw, the four fold changes and the interaction ratio were calculated. Posterior means and 95% credible intervals were calculated from the 2.5th and 97.5th percentiles of the resulting distributions (see Table **S5**).

**Table S5**: Bayesian cross-analysis of plasmid loss probabilities. Fold changes compare the conditions indicated in the first column. Values greater than one indicate a higher loss probability in the numerator condition.

| Effect | Posterior mean | 95% credible interval |
| --- | --- | --- |
| Generation time, high copy number $\left(R_H^{(\text{time})}\right)$ | 7.360 | [5.548, 9.584] |
| Generation time, low copy number $\left(R_L^{(\text{time})}\right)$ | 4.042 | [3.011, 5.316] |
| Copy number, $\tau = 24$ min $\left(R_{24}^{(\text{copy})}\right)$ | 2.281 | [1.718, 2.968] |
| Copy number, $\tau = 40$ min $\left(R_{40}^{(\text{copy})}\right)$ | 4.161 | [3.095, 5.466] |
| Interaction ratio ($R_{\text{int}}$) | 1.860 | [1.228, 2.704] |

We also evaluated $\Pr(R_{\text{int}} > 1 \mid \text{data})$ to quantify the posterior probability that the relative generation-time effect was stronger under the high copy number condition. The posterior probability $\Pr(R_{\text{int}} > 1 \mid \text{data})$ was approximately 0.9986. Together, these estimates quantify the main effects of generation time and copy number and assess whether their relative effects interact.

### 10 Age dependence of plasmid copy-number variance in the binomial partitioning model

To further characterize the effect of copy-number control over the cell cycle, we examined the variance of plasmid copy number as a function of cell age in the binomial partitioning model. Unlike the approximately constant variance suggested by the division-level comparison in the main text, the age-resolved variance exhibits a nonmonotonic pattern (Fig. **S4**). The variance initially decreases during the early part of the cell cycle, reaches a minimum at intermediate ages, and subsequently increases toward division.

Despite this nonmonotonic behavior in the absolute variance, the coefficient of variation (CV) decreases over the cell cycle (Fig. **S5**), reflecting the increase in mean plasmid copy number as the cell grows. Thus, copy-number fluctuations become smaller relative to the mean over the course of the cell cycle, even though the absolute variance does not decrease monotonically.

### 11 Supplementary Simulation Results

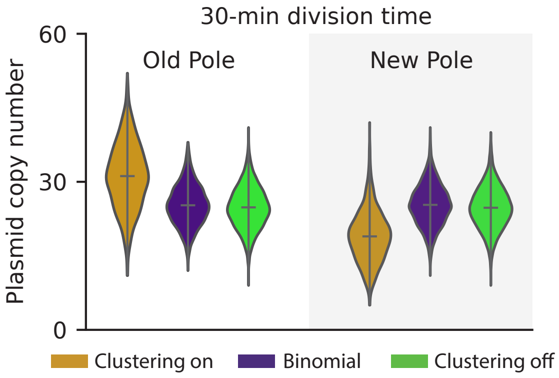



**Fig. S3**: **Turning off plasmid clustering yields a binomial-like distribution of plasmids across the cell poles.** Setting the clustering parameter to zero (i.e., $\beta = 0$), thereby allowing plasmids to migrate freely between the poles, results in a symmetric distribution of plasmids between the two poles that resembles binomial segregation. Violin plots show the distributions, and horizontal markers indicate the mean plasmid copy number. At the old pole, the mean and standard deviation are 31.16 (SD = 6.67) for the full model (orange), 25.24 (SD = 4.14) for the binomial model (purple) and 24.82 (SD = 4.26) for the clustering-off model (green). At the new pole, the corresponding values are 18.94 (SD = 5.18) for the full model (orange), 25.33 (SD = 4.14) for the binomial model (purple) and 24.74 (SD = 4.21) for the clustering-off model (green). To quantify the similarity between the binomial and clustering-off models, we calculated the Wasserstein-1 distance between their plasmid copy number distributions. The Wasserstein-1 distances were 0.4307 for the old pole and 0.5895 for the new pole, indicating that the two distributions differ by less than one plasmid copy on the Wasserstein scale at either pole. Together with the close agreement in their means and standard deviations, these results support the conclusion that the clustering-off model closely approximates binomial segregation.

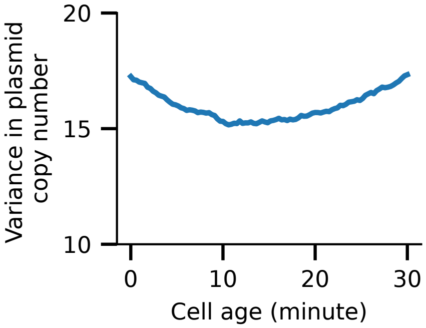


**Fig. S4**: **Variance in plasmid copy number as a function of cell age for the binomial partitioning model.** Simulations were performed assuming a division time of 30 min. The variance initially decreases during the early part of the cell cycle, reaches a minimum at intermediate ages, and subsequently increases toward division, indicating a nonmonotonic age dependence of copy-number variance.

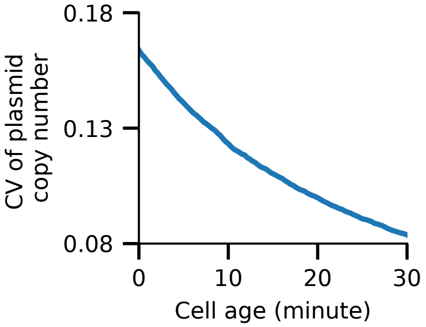


**Fig. S5**: **Coefficient of variation of plasmid copy number as a function of cell age for the binomial partitioning model.** Simulations were performed assuming a division time of 30 min. In contrast to the nonmonotonic behavior of the variance, the CV decreases over the cell cycle, indicating that plasmid copy-number fluctuations become smaller relative to the increasing mean copy number as the cell approaches division.

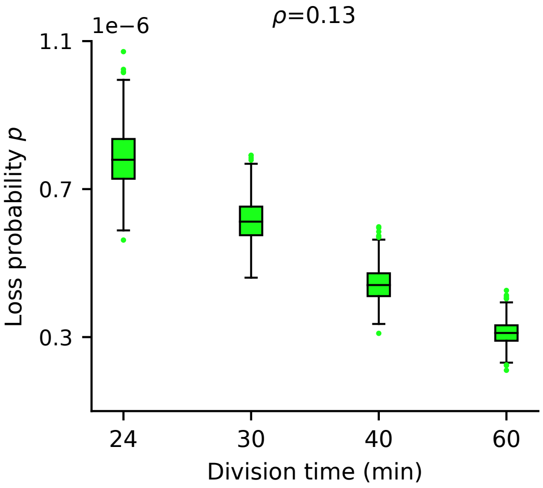


**Fig. S6**: **Simulated plasmid loss probability for different growth conditions.** Loss probabilities from simulations with the four generation times of 24, 30, 40, and 60 min show a decreasing trend.

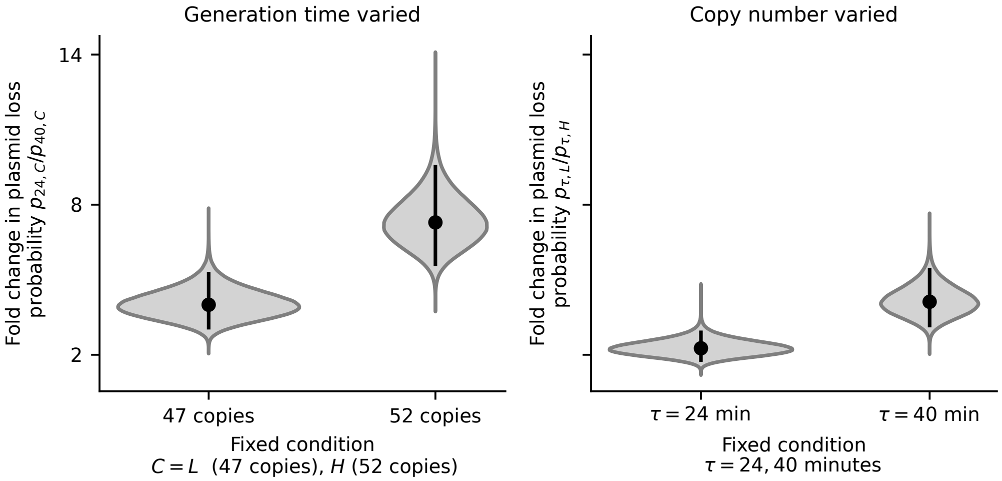


**Fig. S7**: **Posterior distributions of the fold changes in plasmid loss probability associated with varying generation time (left) and copy number (right).** Black dots indicate posterior medians, while vertical lines represent the 95% credible intervals. The posterior means indicate that decreasing generation time from 40 to 24 minutes is associated with approximately 4.04-fold and 7.36-fold increases in plasmid loss probability at 47 and 52 copies, respectively. Similarly, decreasing copy number from 52 to 47 is associated with approximately 2.28-fold and 4.16-fold increases in plasmid loss probability at generation times of 24 and 40 minutes, respectively. These results suggest that both shorter generation times and lower copy numbers are associated with increased plasmid loss probability, with generation time having a more pronounced effect than copy number. The corresponding posterior summaries, including the 95% credible intervals, are provided in Table **S5**.

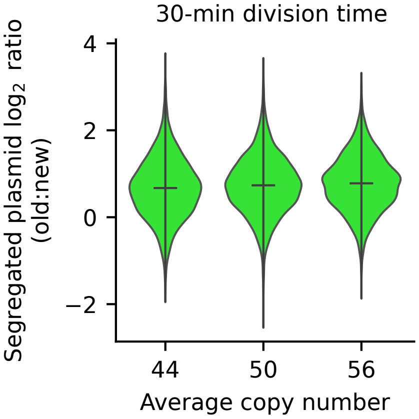


**Fig. S8**: **Distribution of the** $\log_2$ **plasmid copy number ratio (old/new) at a fixed division time of 30 min for different average copy numbers.** We considered three average copy numbers at cell division: 44, 50, and 56. The mean $\log_2$ ratio corresponds to an average old-to-new pole copy number ratio of approximately 1.5926, 1.6631, and 1.7169, respectively. The standard deviation of the $\log_2$ ratio decreased modestly with increasing copy number (0.7036, 0.6724, and 0.6366), indicating that the variability in partitioning asymmetry remained broadly comparable across the three conditions. Likewise, the distributions of partitioning asymmetry remained similar across the range of copy numbers considered. Pairwise Wasserstein-1 distances between the corresponding ratio distributions were 0.0662 (44 vs. 50), 0.1270 (44 vs. 56), and 0.0656 (50 vs. 56), indicating relatively small differences between the distributions.

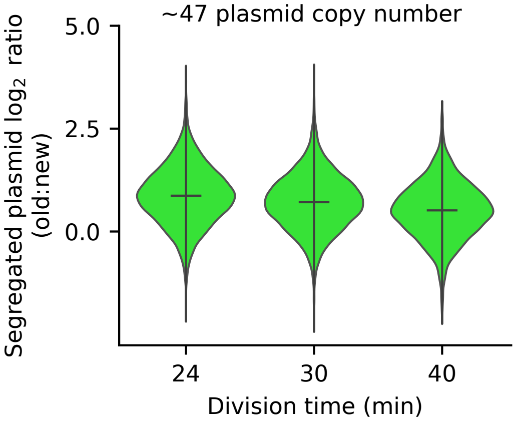


**Fig. S9**: **Distribution of the** $\log_2$ **plasmid copy number ratio (old/new) for different division times at a fixed average copy number.** We considered division times of 24, 30, and 40 min while keeping the average plasmid copy number fixed at around 47. The mean $\log_2$ ratios correspond to average old-to-new pole copy number ratios of approximately 1.8289, 1.6382, and 1.4273, respectively. The standard deviations of the $\log_2$ ratios remained comparable across all three conditions (0.7035, 0.6838, and 0.6795), indicating that the variability in partitioning asymmetry changed little with division time. In contrast, increasing the division time produced a noticeable shift in the distribution toward more symmetric plasmid inheritance. Pairwise Wasserstein-1 distances between the corresponding ratio distributions were 0.2270 (24 vs. 30 min), 0.4700 (24 vs. 40 min), and 0.2431 (30 vs. 40 min), with the largest distributional difference occurring between the most widely separated division times.

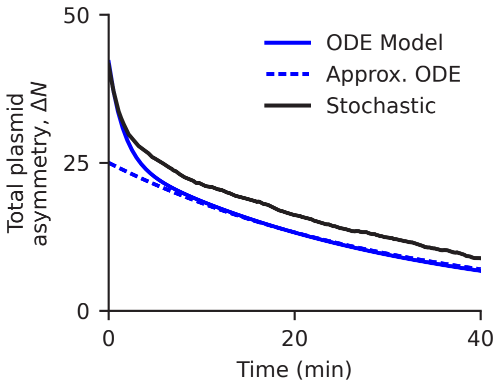


**Fig. S10**: **Comparison of total plasmid asymmetry obtained from the linear ODE and the stochastic simulation without replication.** The stochastic simulation agrees qualitatively with the linear ODE, with both exhibiting an exponential decay in total plasmid asymmetry over time. To eliminate plasmid replication, the RNA II replication rate in the stochastic simulation was set to zero, and plasmids in one cell were simulated from birth to division with initial conditions chosen to match those of the ODE. The dotted line denotes the theoretical post-transient trajectory predicted by the linear ODE, given by $\Delta N = 25 \exp\left(-2\rho \frac{\kappa}{\nu+\kappa+2\rho} t\right)$.

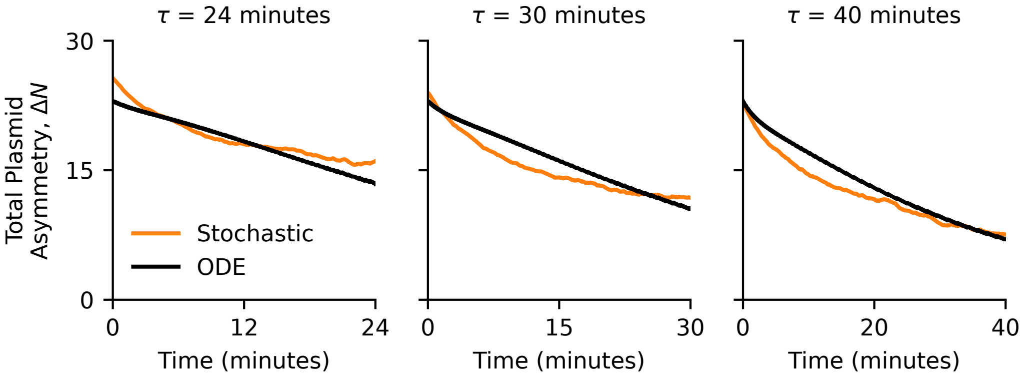


**Fig. S11**: **Comparison of total plasmid asymmetry obtained from the linear ODE with replication and the stochastic simulation.** The stochastic simulation agrees qualitatively with the linear ODE model with replication, with both exhibiting a decay in total plasmid asymmetry over time. The stochastic simulation was performed using 400 independent lineages, each consisting of 10 cells, and the mean plasmid trajectory was recorded for the 10th-generation cells. The orange trajectories represent the mean of the stochastic trajectories. The initial condition set for all settings in the deterministic model is 23 plasmid copies.

### 12 Supplementary experimental methods

#### Counterselection of plasmid-free founder cells with an ampicillin pulse

Ensuring that the founding population of each well is completely devoid of plasmid free cells is critical for the fluctuation based assay employed. Therefore, we asked whether we can use ampicillin's bactericidal action in actively dividing cells to reduce the fraction of plasmid free cells in the seeding culture. CG11 transformed with pCDG600 were grown to saturation overnight in LB supplemented with 100 $\mu g/ml$

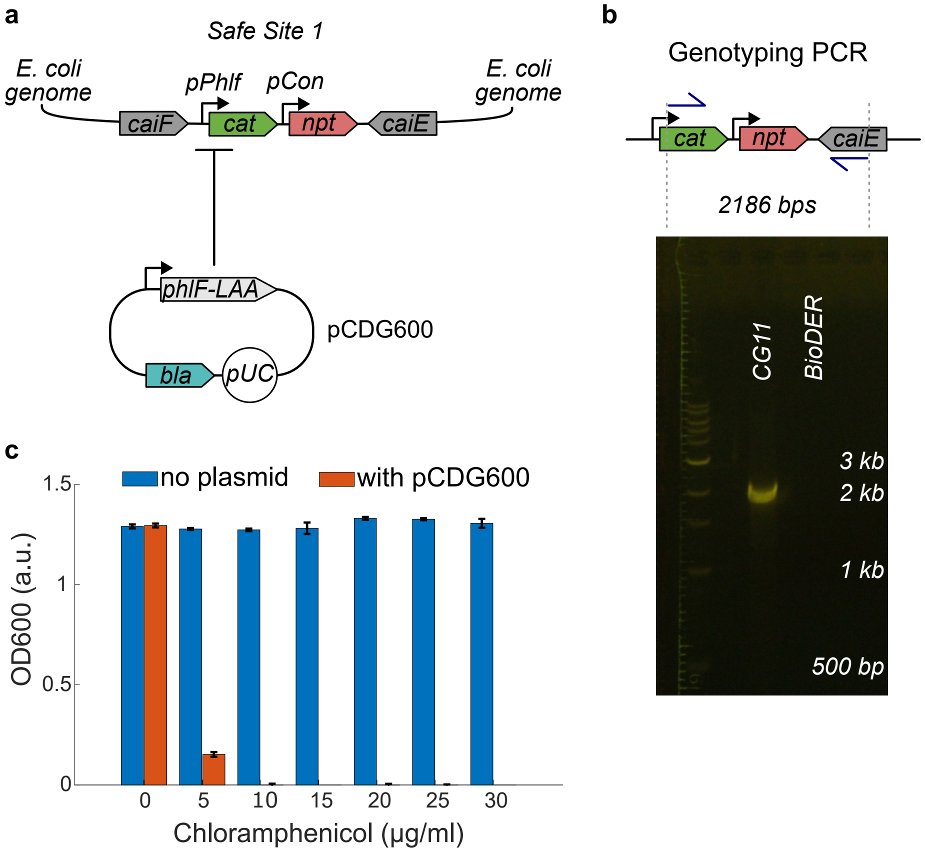



**Fig. S12**: Functional validation of the selection strain CG11. (**a**) The PhlF regulated chloramphenicol resistance gene and the constitutively expressed kanamycin resistance gene are integrated at the Safe Site 1 locus of the genome. (**b**) A genotyping PCR with primers that bind the chloramphenicol resistance gene and the neighboring *caiE* gene to confirm the site of integration. (**c**) Final cell density, measured by OD600, after 24 hours of growth of CG11 cells with and without the plasmid that expresses the PhlF repressor at different levels of added chloramphenicol.

ampicillin. The cultures were then diluted by a factor of $10^3$ in LB supplemented with 100 $\mu g/ml$ or 300 $\mu g/ml$ ampicillin or LB without antibiotics. After 2 hours of growth, ampicillin was added to the cultures without antibiotic to a final concentration of 300 $\mu g/ml$, and all 3 conditions were allowed to grow for 2 more hours. Afterwards, the cells were plated on LB plates with 20 $\mu g/ml$ kanamycin to estimate the total cell density and LB plates with 30 $\mu g/ml$ chloramphenicol to estimate the density of the plasmid free cells. For each biological replicate we calculated the fraction of plasmid free cells as the mean plasmid free cell density divided by the mean total cell density measured across 3 technical replicates, without error propagation.

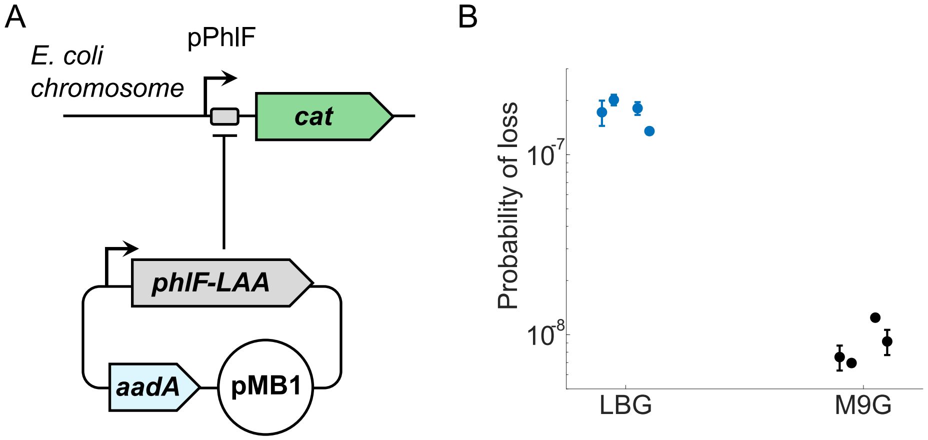


**Fig. S13**: A trade-off between growth rate and plasmid stability is also observed for a plasmid bearing a pMB1 origin of replication. (A) Schematic of the new plasmid containing a pMB1 origin of replication and a spectinomycin resistance marker. (B) Measured probability of loss in LBG and M9G. Each point represents a biological replicate and the error bars standard deviation propagated from the population size estimation.

**Table S6**: Plasmids used in this study.

| Plasmid | Content | Origin | Ant. Res. | Used in |
| --- | --- | --- | --- | --- |
| pCDG600 | pJ23115-BCD09-phlF-LAA | pUC | AmpR | Fig. 5, S12, S14 |
| pCDG601 | pJ23115-BCD09-phlF-LAA | pMB1 | SpecR | Fig. S13 |
| pCDG602 | pPhlF-BCD17-cat-SS1 HA | pSC101(ts) | KanR | Strain construction |

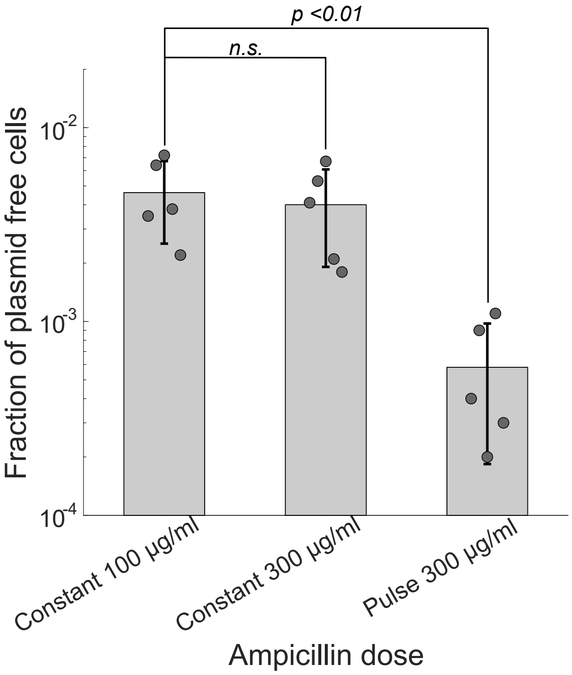


**Fig. S14**: Minimizing the fraction of plasmid free cells with a high dose ampicillin pulse. Fraction of plasmid free cells after 4 hours of growth with constant levels of ampicillin (100 or 300 $\mu g/ml$) or after 2 hours with no ampicillin followed by 2 hours with 300 $\mu g/ml$.
